# RBM33 O-GlcNAcylation guides nuclear export of *HMGB1* mRNA to drive liver fibrosis

**DOI:** 10.64898/2026.12.17.774846

**Authors:** Lei Zhang, Shi-ying Cai, Man Mohan Shrestha, Cuijuan Han, Lauren Malouin, Eric Wang, Mario Strazzabosco, James L. Boyer, Xiaoyong Yang

**Author notes:** **Corresponding author:** Xiaoyong Yang.

## Abstract

**Background & Aims:** Biliary injury leads to portal fibrosis, yet the molecular mechanisms of this pathogenesis remain poorly defined. The study aims to investigate the functional role of cholangiocyte O-GlcNAcylation in portal fibrosis.

**Methods:** Liver expression of O-GlcNAc transferase (OGT) in healthy subjects and patients with biliary diseases as well as in cholestatic mice was examined. Cholangiocyte-specific *Ogt* overexpression and knockout mice, together with pharmacologic OGT inhibition using OSMI-4, were used to define the functional roles of OGT in biliary injury murine models.

**Results:** OGT expression was markedly increased in bile ducts from patients with PSC and PBC and BDL mice. Cholangiocyte-specific Ogt overexpression exacerbated bile duct proliferation and fibrosis after BDL, whereas Ogt deletion attenuated fibrosis and reduced CK19 staining. Consistently, pharmacological inhibition of OGT using OSMI-4 attenuated liver fibrosis in both BDL and ANIT-induced cholestatic mice. Unbiased transcriptomic analysis revealed a strong positive correlation between OGT and the RNA-binding protein RBM33. Subsequent mechanistic studies revealed that OGT interacted with and O-GlcNAcylated RBM33, leading RBM33 to bind the 5′ UTR of HMGB1 mRNA and increasing its cytoplasmic distribution. In vitro studies demonstrated that extracellular HMGB1 activated ERK and AKT signaling in portal fibroblasts, stimulating the expression of fibrogenic genes. Knockdown of cholangiocyte Hmgb1 expression and neutralization of extracellular HMGB1 each attenuated OGT/O-GlcNAc-driven profibrogenic responses.

**Conclusion:** We identified OGT-RBM33-HMGB1 signaling as a novel pathway that connects bile duct injury and portal fibrogenesis in biliary diseases. Blocking this signaling may represent a therapeutic strategy for reducing portal fibrosis in patients with PSC and PBC.

## Introduction

Biliary injury can result from bile duct obstruction, drug toxicity, autoimmune diseases such as primary biliary cholangitis (PBC) and primary sclerosing cholangitis (PSC), and developmental disorders such as biliary atresia. Despite their diverse etiologies, these diseases commonly feature portal inflammation and fibrosis [1, 2]. The mechanisms of portal fibrogenesis remain poorly understood, and specific antifibrotic treatments are lacking. Cholangiocytes lining the biliary tree are primary targets of injury and may initiate fibrogenic signals that activate portal fibroblasts and hepatic stellate cells [3, 4]. Defining these signals may reveal therapeutic targets for cholestatic liver disease.

Protein O-GlcNAcylation is dynamically regulated by O-GlcNAc transferase (OGT), which adds O-linked N-acetylglucosamine (O-GlcNAc) to serine and threonine residues, and O-GlcNAcase (OGA), which removes it. This reversible modification senses nutrient availability and regulates transcription, signal transduction, and metabolism [5]. Dysregulation of OGT and O-GlcNAcylation has been implicated in metabolic liver disease [6, 7], yet its role in cholangiocyte biology and cholestatic liver fibrosis has not been investigated.

RNA-binding motif protein 33 (RBM33) is a nuclear RNA-binding protein involved in mRNA processing, stability, and export [8, 9]. RBM33 recruits RNA-modifying enzymes to selected transcripts, regulating their maturation and trafficking [9]. However, the role of RBM33, as well as other RBM family members, in cholangiocyte RNA regulation and their contribution to cholestatic liver injury and fibrosis remain largely undefined.

High mobility group box 1 (HMGB1) is a damage-associated molecular pattern (DAMP) protein that, when released from injured or stressed cells, activates inflammatory and fibrogenic signaling through TLR4 and RAGE [10]. Elevated levels of serum HMGB1 have been reported in patients with cholestatic liver disease [11]. HMGB1 also promotes hepatic stellate cell and portal fibroblast activation in vitro [11]. However, the mechanisms regulating its production, release, and mRNA trafficking in cholangiocytes remain unclear.

Here we identify an OGT–RBM33–HMGB1 axis in cholestatic liver fibrosis. OGT-mediated RBM33 O-GlcNAcylation promotes HMGB1 mRNA redistribution, while extracellular HMGB1 activates portal fibroblasts. OGT inhibition attenuates fibrosis in vivo, supporting this pathway as a potential therapeutic target in cholestatic liver disease.

## Methods

### Human PBC and PSC samples

Liver specimens were acquired from the Liver Tissue Cell Distribution System at the University of Minnesota (funded by National Institutes of Health Contract # HSN276201200017C). The clinical research was in compliance with the ethical principles of the Declaration of Helsinki. Control samples consisted of liver tissues described as normal in the available pathology records. Detailed demographic and clinical characteristics of the patients with PSC and PBC whose liver tissues were used for histological staining are summarized in Supplementary Table 1.

### Animal studies

All animal experiments were approved by the Institutional Animal Care and Use Committee (IACUC) of Yale University (protocol number: 2024-11261) and were performed in accordance with institutional guidelines and ARRIVE guidelines. Wild-type C57Bl/6 mice, KRT19-CreERT mice, Ogt-flox and Rosa26-STOP^flox^-rOGT mice were purchased from the Jackson Laboratory. The animals were kept in a pathogen-free environment on a controlled 12-hour light/dark regime in the animal facility of Yale University. All mice had free access to food and water.

### Portal Fibroblast Isolation

Detailed procedures were adapted from previously published studies [12, 13] and are briefly summarized below. Livers were perfused and digested using the pronase/collagenase method and cells were then centrifuged to pellet the hepatocytes. The remaining non-parenchymal cell fraction was in the supernatant. To enrich for portal fibroblast-like cells, vitamin A fluorescence was used to exclude vitamin A positive HSCs, and the vitamin A negative NPC fraction was further enriched for CD90.2⁺ cells using the MojoSort™ Mouse CD90.2 Selection Kit (BioLegend, San Diego, CA, USA; catalog no. 480101) according to the manufacturer’s instructions. Primary portal fibroblasts were obtained from at least three independent cell preparations.

Other detailed materials and methods are provided in the Supplementary files.

## Results

### OGT expression is elevated in cholangiocytes in human and murine cholestatic livers

To investigate whether protein O-GlcNAcylation controlled by OGT and OGA is altered in cholestatic liver disease, we first examined *OGT* and *OGA* expression in publicly available transcriptomic data from human PSC and PBC liver tissue (GSE159676). OGT mRNA was elevated in PSC and trended upward in PBC, whereas OGA remained unchanged (**Fig. S1A)**. In a Yale cohort, OGT mRNA was increased in both diseases (**Fig. 1A**). To further define the relevance of OGT in cholestatic injury, we examined its relationship with key fibrotic markers in the same dataset. OGT expression positively correlated with the portal fibroblast marker THY1 and the profibrogenic mediator TIMP1 in the PSC and PBC datasets (**Fig. S1B**). Subsequent analysis of publicly available single-cell transcriptomic data (cellxgene: https://cellxgene.cziscience.com/) showed increased cholangiocyte OGT expression in PSC and PBC, from a scaled gene expression of 0 in normal controls to 0.70 and 0.86, respectively (**Figs. 1B and 1C**). In contrast, *OGA* expression remained largely unchanged at the single-cell level across normal, PSC, and PBC cholangiocytes (**Fig. S1C**). Liver sections from PSC, PBC, and healthy controls were stained for Sirius Red, CK19, and OGT (**Figs. 1D and S1D**). Consistent with the observations in human PSC and PBC livers, Ogt expression was markedly upregulated in cholangiocytes of mouse livers 7 days after bile duct ligation (**Figs. 1E and S1E**). Immunostaining with RL2, a pan-O-GlcNAc antibody, revealed a marked increase in global O-GlcNAcylation in cholangiocytes following BDL, consistent with elevated OGT expression observed in cholestatic liver (**Figs. 1F and S1F**).

**Figure 1.**
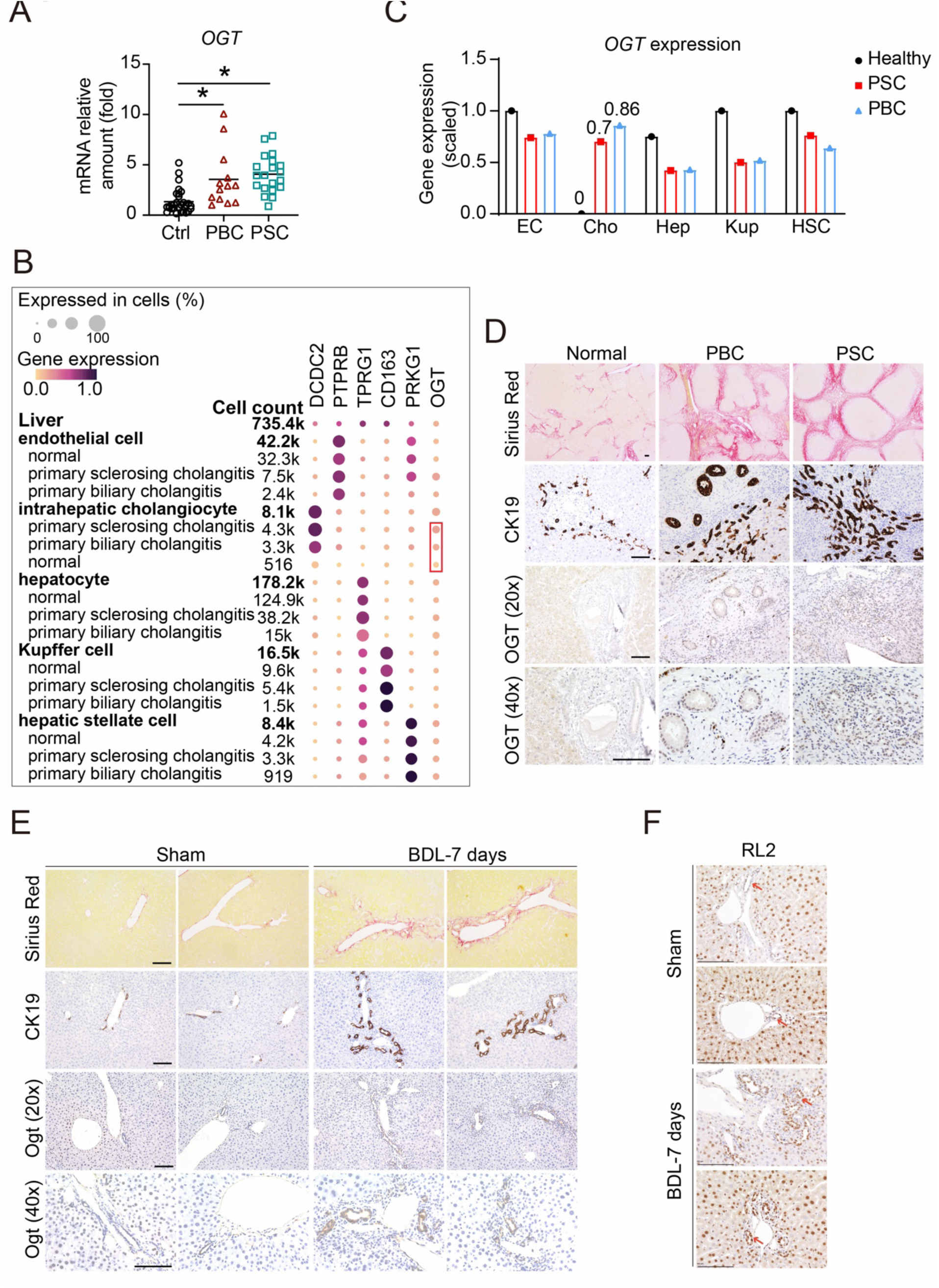
OGT expression is elevated in cholangiocytes in human and murine cholestatic livers. (A) Relative *OGT* mRNA level in the livers of indicated groups from Yale cohort. (B) Human liver single cell analysis for *OGT* from cellxgene. (C) Expression profiling of *OGT* across major hepatic cell populations in public single-cell RNA-seq datasets. (D) Representative Sirius Red staining and immunohistochemical staining images of CK19 and OGT expression in human liver sections. Late-stage PSC/PBC cases were selected to highlight the fibrotic phenotype. n = 6-9 subjects/group. Scale bars, 100 μm. (E) Representative Sirius red staining, immunohistochemical staining images of CK19 and OGT expression in liver sections of mice. n = 3 subjects/group. Scale bars, 100 μm. (F) Representative immunohistochemical staining images of RL2 in liver sections of mice. n = 3 subjects/group. Scale bars, 100 μm.

### Cholangiocyte OGT drives BDL-induced cholestatic liver fibrosis

Given the induction of OGT in cholangiocytes following cholestatic injury, we next investigated its functional role in biliary injury and early fibrogenic responses using BDL as a well-established model of obstructive cholestasis. To determine the functional consequence of elevated cholangiocyte OGT in vivo, we generated cholangiocyte-specific *Ogt* overexpression mice by crossing *Rosa26-STOPflox-rOGT* mice with *KRT19-CreER* mice (**Fig. S2A**). Following tamoxifen administration, *Rosa26-STOPflox-rOGT; KRT19-CreER⁺/⁻* (OGT-OE) mice exhibited efficient and specific OGT overexpression in cholangiocytes, confirmed by immunostaining (**Fig. S2B**). OGT-OE and wild-type (WT) littermates were subjected to BDL or sham as outlined in the experimental schematic (**Fig. 2A**). Serum ALT and ALP levels were comparable between sham-operated OGT-OE and WT mice but were elevated in OGT-OE mice following BDL (**Fig. 2B**). Fibrogenic gene expression, including *Col1a1* and *Pai1*, was significantly elevated in OGT-OE BDL livers compared with WT BDL controls, but not in sham-operated groups (**Fig. 2C**). Blinded assessment of liver hematoxylin and eosin histology revealed significant increase in bile duct proliferation and liver fibrosis in the OGT-OE mice after BDL (**Fig. 2D**), whereas necrosis and inflammation scores did not differ significantly; necrosis scores trended lower in OGT-OE BDL livers despite higher serum transaminases, which may reflect the limited dynamic range of necrosis scoring at this time point. This finding was confirmed by Sirius Red and CK19 staining of liver sections (**Fig. 2E**), and measurements of hepatic hydroxyproline content (**Fig. 2F**). Protein levels of α-SMA and CK19 were correspondingly increased in OGT-OE BDL mice (**Fig. 2G**).

**Figure 2.**
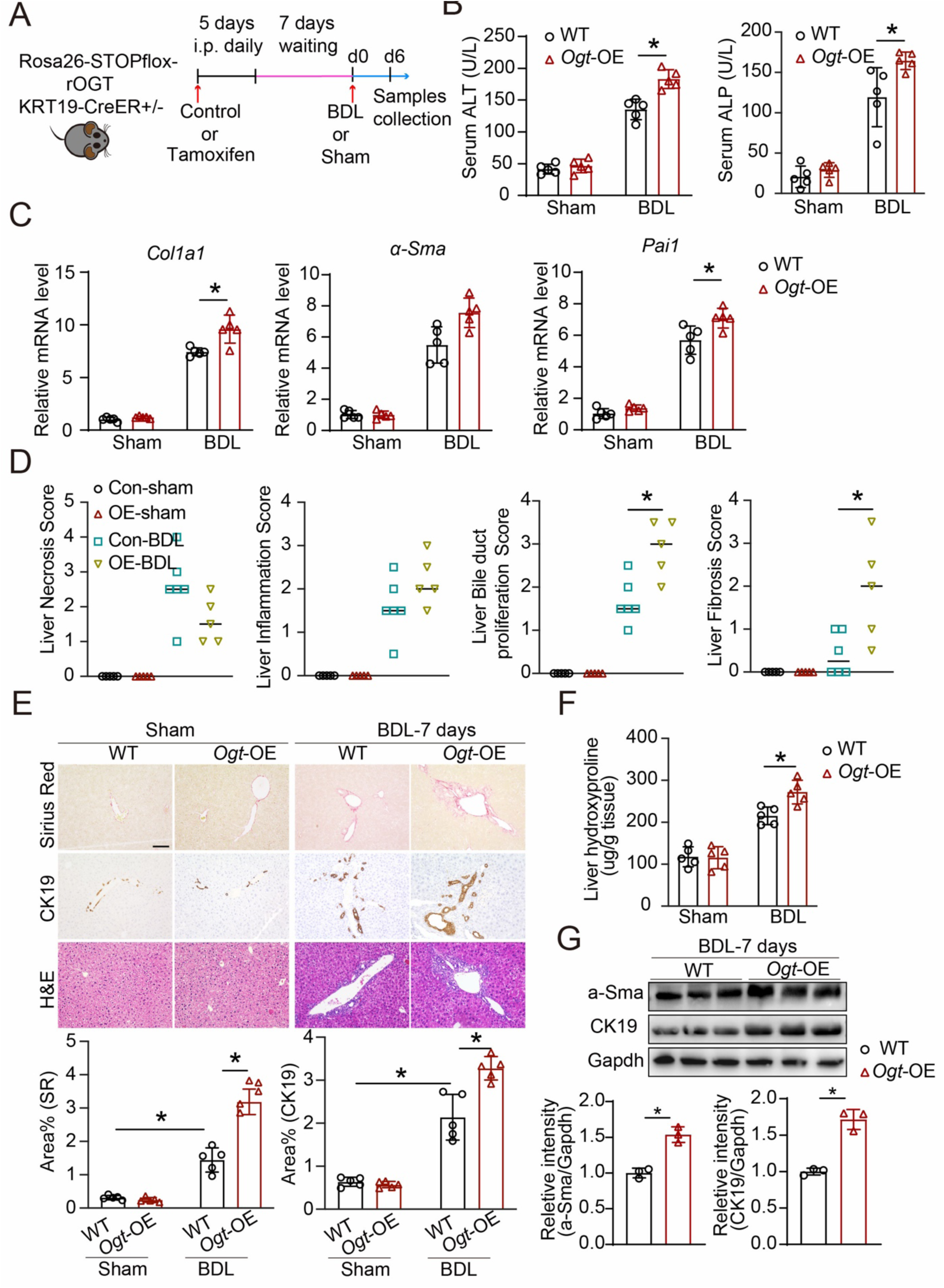
Cholangiocyte OGT drives BDL-induced cholestatic liver fibrosis. (A) Scheme for the experimental strategy of sham or BDL on *Ogt*-overexpression or WT mice. (B) Serum levels of ALT and ALP in the indicated groups of mice. n = 5 mice per group. (C) Relative mRNA levels of fibrosis-related genes in the livers of indicated groups of mice. n = 5 mice per group. (D) Histology assessment (scores) of liver necrosis, inflammation, bile duct proliferation and fibrosis. n = 5-6 mice per group. (E) Hematoxylin and eosin, Sirius red staining and immunohistochemical staining images of CK19 in liver sections of indicated groups of mice (upper panel). Scale bars, 100 μm. Representative quantification of the relative positive area of Sirius Red staining and CK19 immunohistochemical staining in liver tissues (lower panel). n = 5 mice per group. (F) Biochemical analysis of liver hydroxyproline content. n = 5 mice per group. (G) Representative western blots of a-Sma and CK19 protein levels in the livers. Gapdh served as the loading control.

To assess the requirement for cholangiocyte OGT, we generated Ogt knockout (OGT-KO) mice (**Fig. S2C**). Cholangiocyte-specific Ogt deletion had minimal effects under sham conditions. Following BDL, OGT-KO mice showed reduced serum AST and ALP levels and fibrogenic gene expression, Col1a1, compared with WT controls (**Figs. S2D and S2E**). Blinded assessment showed a trend toward reduced bile duct proliferation and significantly decreased fibrosis in OGT-KO mice after BDL, with no significant differences in necrosis or inflammation (**Fig. S2F**). This finding was confirmed by Sirius Red and CK19 staining of liver sections (**Fig. S2G**), and measurements of hepatic hydroxyproline content (**Fig. S2H**). Together, these complementary gain- and loss-of-function studies support a pathogenic role for cholangiocyte OGT in promoting cholestatic liver fibrosis and ductular reaction following biliary injury.

### Pharmacological inhibition of OGT attenuates cholestatic liver fibrosis

To assess the effect of early pharmacological OGT inhibition on the development of cholestatic fibrosis, we treated OGT-OE BDL mice with the selective OGT inhibitor OSMI-4 (50 mg/kg i.p. daily, beginning one day after BDL) for six days (**Fig. 3A**). RL2 immunostaining showed reduced O-GlcNAcylation from OSMI-4-treated mice compared with vehicle-treated controls (**Fig. S3A**). Consistent with decreased serum AST, ALT and ALP levels, OSMI-4 treatment also reduced mRNA levels of fibrotic markers, including *Col1a1* and *α-Sma* (**Figs. 3B and 3C**). Blinded histological assessment showed decreased bile duct proliferation and fibrosis in OSMI-4-treated mice 7 days after BDL, with no significant differences in necrosis or inflammation (**Fig. 3D**). The findings were confirmed by Sirius Red and CK19 staining of liver sections (**Figs. 3E and S3B**), and measurements of hepatic hydroxyproline content (**Fig 3F**). Protein levels of α-SMA and CK19 were correspondingly decreased in OSMI-4-treated BDL mice (**Fig S3C**), supporting the anti-fibrotic effect of OGT inhibition.

**Figure 3.**
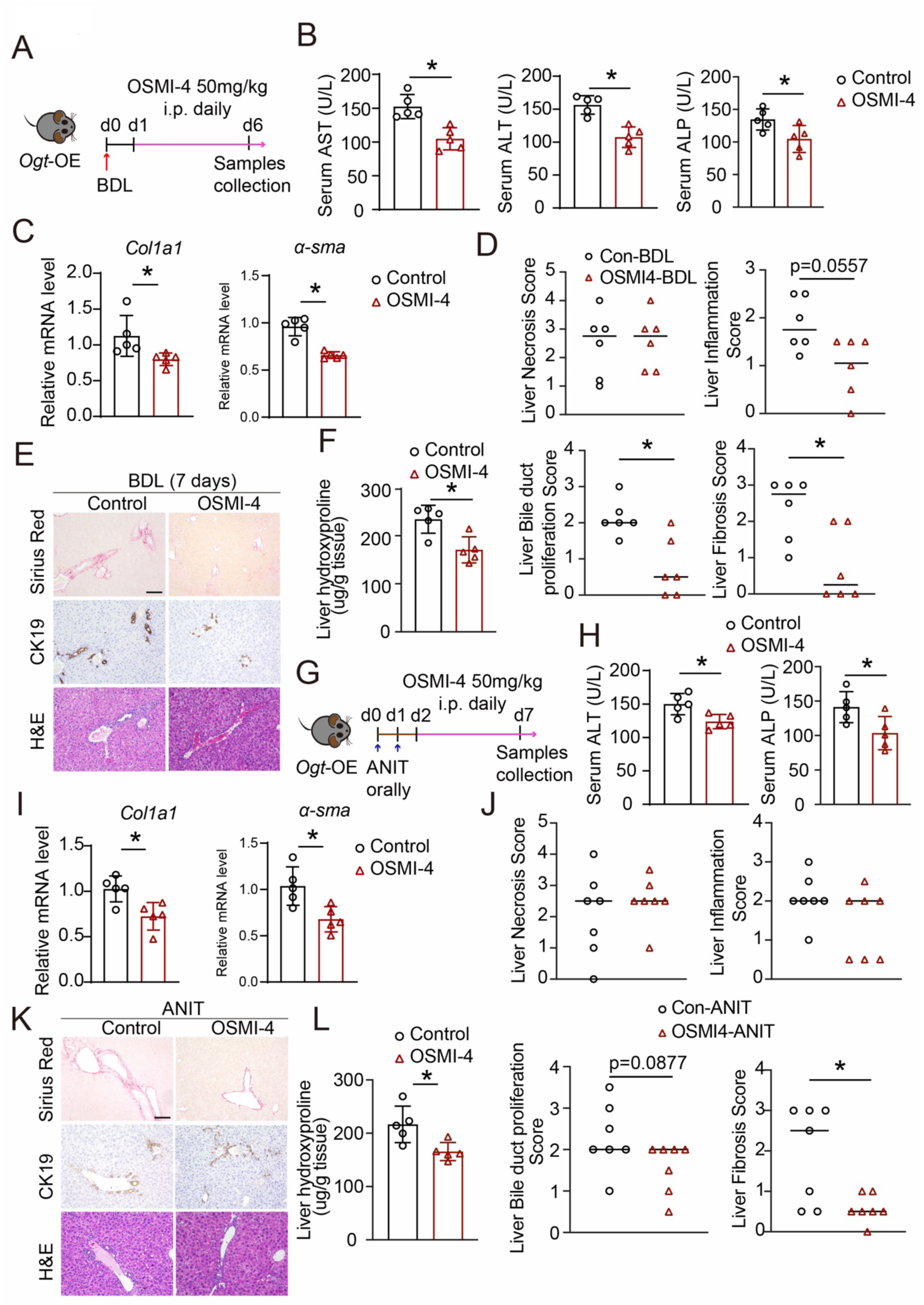
Pharmacological inhibition of Ogt attenuates cholestatic liver fibrosis. (A) Scheme for the experimental strategy of BDL on OGT-OE mice treated with OSMI-4. (B) Serum levels of ALT, AST and ALP in the indicated groups of mice. n = 5 mice per group. (C) Relative mRNA levels of fibrosis-related genes in the livers of indicated groups of mice. n = 5 mice per group. (D) Histology assessment (scores) of liver necrosis, inflammation, bile duct proliferation and fibrosis. n = 6 mice per group. (E) Hematoxylin and eosin, Sirius red staining and immunohistochemical staining images of CK19 in liver sections of indicated groups of mice. n = 5 mice per group. Scale bars, 100 μm. (F) Biochemical analysis of liver hydroxyproline content. n = 5 mice per group. (G) Scheme for the experimental strategy of ANIT administration to OGT-OE mice treated with OSMI-4. (H) Serum levels of ALT and ALP in the indicated groups of mice. n = 5 mice per group. (I) Relative mRNA levels of fibrosis-related genes in the livers of indicated groups of mice. n = 5 mice per group. (J) Histology assessment (scores) of liver necrosis, inflammation, bile duct proliferation and fibrosis. n = 7 mice per group. (K) Hematoxylin and eosin, Sirius red staining and immunohistochemical staining images of CK19 in liver sections of indicated groups of mice. n = 5 mice per group. Scale bars, 100 μm. (L) Biochemical analysis of liver hydroxyproline content. n = 5 mice per group.

To assess OGT inhibition in a complementary injury model, we administered OSMI-4 to ANIT-treated mice (**Fig. 3G**). OSMI-4 significantly reduced serum ALT and ALP levels, periductal fibrosis, and fibrogenic gene expression in the ANIT model (**Figs. 3H–3L, S3D, and S3E**). However, bile duct proliferation scores and CK19 immunostaining did not differ significantly (**Figs. 3J, 3K, and S3D**). These findings suggest that the effects of OGT inhibition on ductular responses may differ between the BDL and ANIT models, potentially reflecting differences in their underlying injury mechanisms and pathological responses.

### Thiamet G treatment in cholangiocytes promotes portal fibroblast proliferation and activation

To investigate cholangiocyte–fibroblast paracrine signaling, conditioned medium (CM) from primary cholangiocytes treated with the O-GlcNAcase inhibitor Thiamet-G (TMG) was transferred to primary portal fibroblasts (**Fig. 4A**). Fibroblasts received control or TMG CM, with or without FGF2. After 48 hours, TMG CM alone did not significantly alter Cycd1, Cyce, or Pcna expression, but enhanced their expression in the presence of FGF2 (**Fig. 4B**). To assess apoptotic signaling, portal fibroblasts were incubated with TMG CM and treated with 5 or 10 μM curcumin, an inducer of cell cycle arrest and apoptosis. qPCR analysis showed that TMG-conditioned medium reduced Puma expression at 10 μM curcumin and increased Bcl2 expression at both concentrations (**Fig. S4A**). Cleaved caspase-3 levels were also decreased, supporting the anti-apoptotic effect of elevated cholangiocyte O-GlcNAcylation on portal fibroblasts (**Fig. S4B**). Compared with control CM, TMG CM increased collagen deposition and Col1a1 expression, with a trend toward increased Sma expression in fibroblasts; TGF-β co-treatment further enhanced these effects (**Figs. 4C and S4C**). These data demonstrate that elevated O-GlcNAcylation in cholangiocytes is sufficient to drive paracrine activation of portal fibroblasts through secreted effector(s).

**Figure 4.**
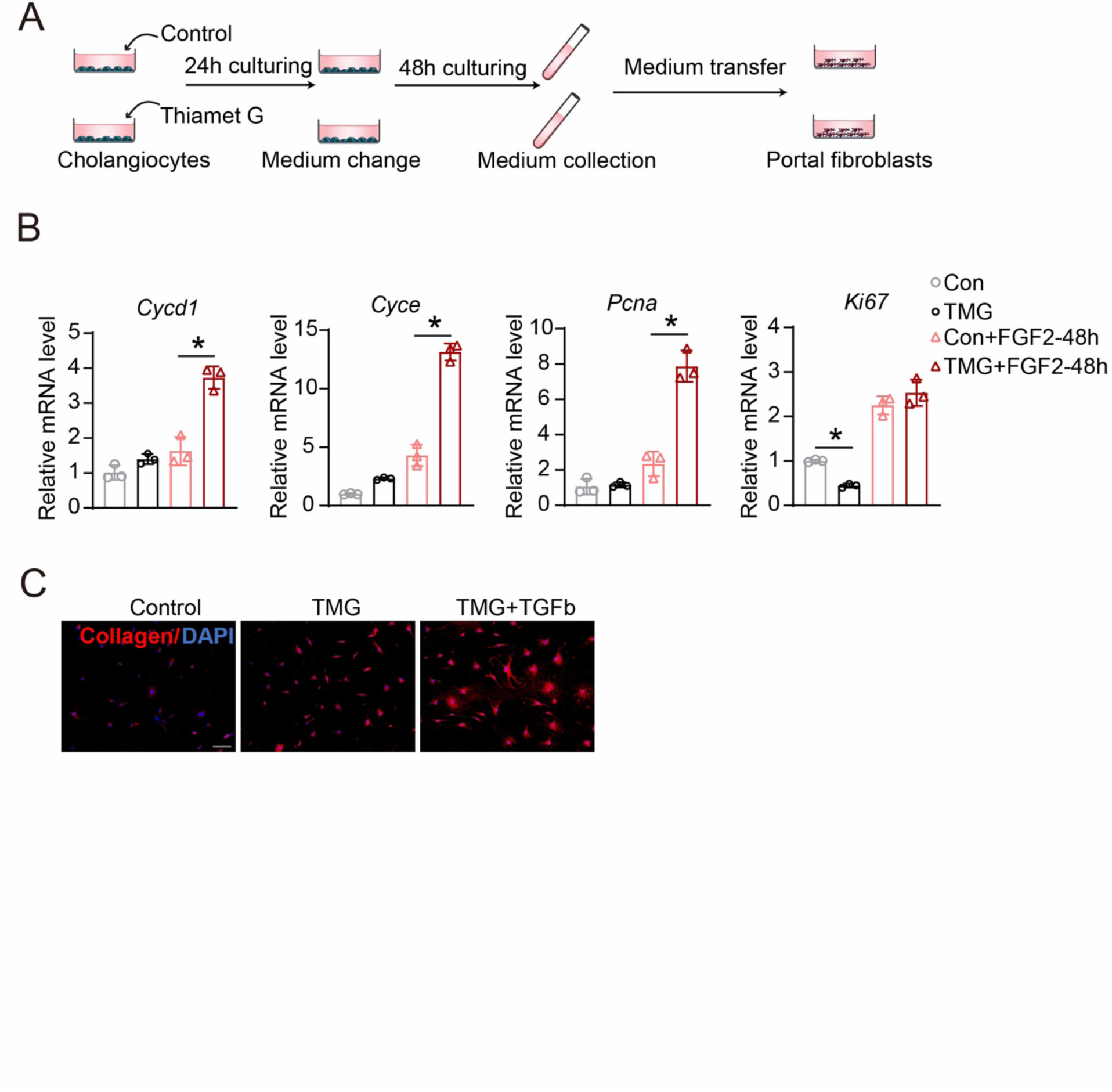
Thiamet G treatment in cholangiocytes promotes portal fibroblast proliferation and activation. (A) The schematic diagram of communication between cholangiocytes and portal fibroblasts. (B) Relative mRNA levels of cell proliferation-related genes in the portal fibroblasts. (C) Representative images of IF staining against Collagen in portal fibroblasts. Scale bar: 100 μm.

### OGT mediates O-GlcNAcylation of RBM33 in cholangiocytes

Chronic biliary injury and fibrosis are accompanied by extensive tissue remodeling, which is also a prominent feature of advanced biliary diseases such as cholangiocarcinoma (CCA). We therefore leveraged the large-scale transcriptomic data available from CCA to explore potential OGT-associated molecular pathways in a setting of extensive biliary remodeling. Analysis of TCGA RNA-seq data via the LinkedOmics platform [14] revealed that RBM33 showed the strongest positive correlation with OGT among the genes examined in CCA (**Fig. 5A**). GEPIA analysis confirmed this association and showed high expression of both genes in CCA (**Figs. S5A and S5B**).

**Figure 5.**
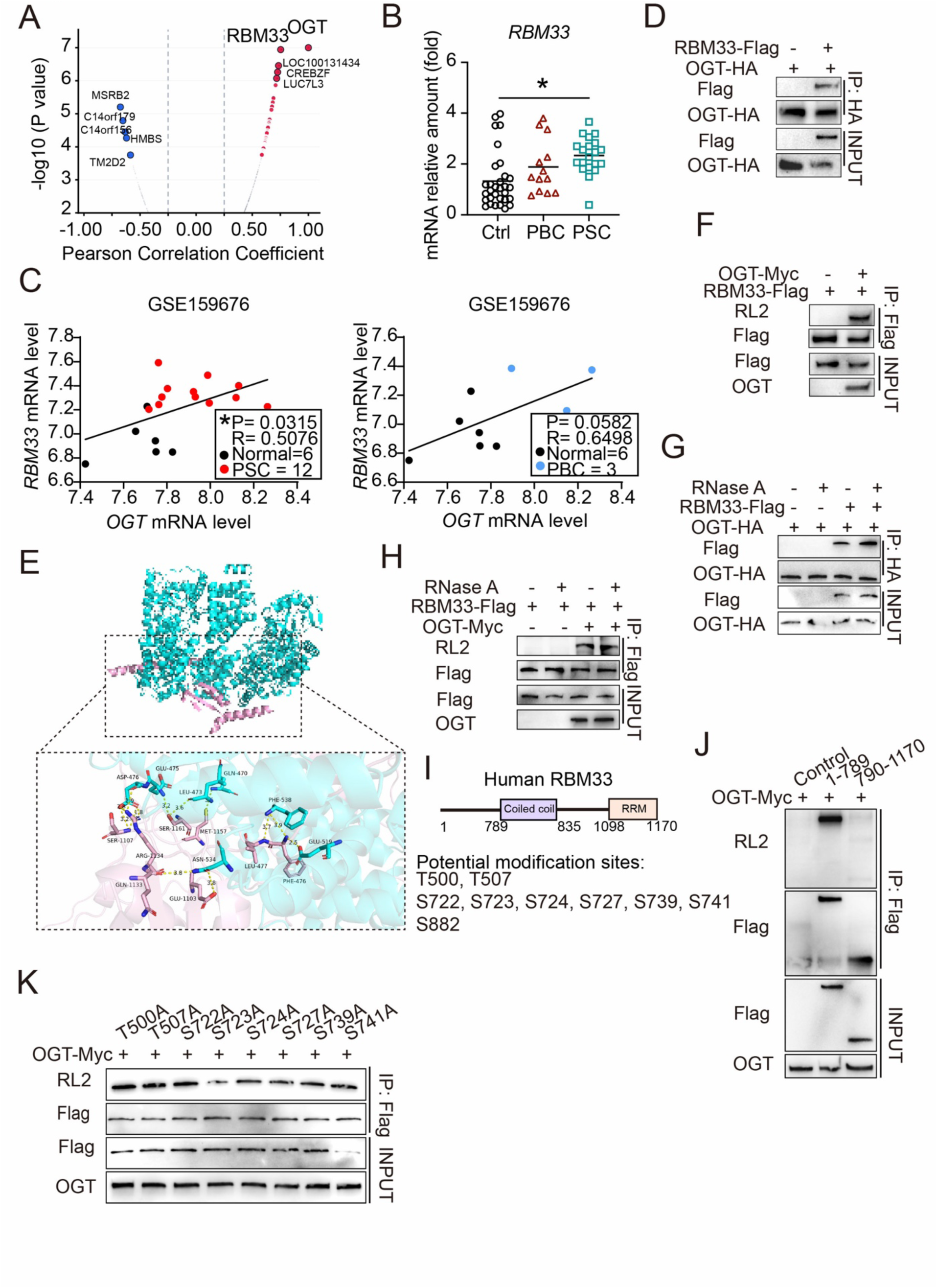
OGT enhances O-GlcNAcylation of RBM33 in cholangiocytes. (A) Pearson correlation analyses of human *OGT* mRNA level in cholangiocarcinoma dataset via the LinkedOmics platform. (B) Relative *RBM33* mRNA level in the livers of indicated groups from Yale cohort. (C) Pearson correlation analyses of the correlation between human *OGT* mRNA level and *RBM33* mRNA level in PSC and PBC from GSE159676. (D) Representative co-IP analysis to evaluate the interaction between OGT and RBM33 that were co-transfected with RBM33-Flag-expressing and HA-OGT-expressing plasmid. (E) Molecular docking analysis illustrating the interaction between OGT (green) and RBM33 (red). (F) Immunoprecipitation and Western blot analysis to evaluate the effect of OGT overexpression on RBM33 O-GlcNAcylation. (G) Representative co-IP analysis to evaluate the interaction between OGT and RBM33 treated with RNase A. (H) Immunoprecipitation and Western blot analysis to evaluate the effect of OGT overexpression on RBM33 O-GlcNAcylation treated with RNase A. (I) Prediction of potential modification sites on RBM33. (J) IP and Western blot analysis to identify the primary modification domain using mutant RBM33 expression constructs. (K) IP and Western blot analysis to identify the primary RBM33 O-GlcNAcylation sites using mutant RBM33 expression constructs

To determine whether this relationship extends to non-malignant cholestatic disease, we examined OGT and RBM33 co-expression in the PSC and PBC gene expression microarray dataset (GSE159676) shown in Figure S1A. RBM33 mRNA was increased in PSC and showed an upward trend in PBC compared with healthy donor liver (**Fig. S5C**). To independently validate these findings, we measured RBM33 mRNA in human liver samples and confirmed its significant increase in PSC (**Fig. 5B**). OGT and RBM33 expression was strongly correlated in PSC, with a similar trend observed in PBC (**Fig. 5C**). Complementary single-cell RNA-seq analyses demonstrated that RBM33 is highly expressed in cholangiocytes from both PSC and PBC patients compared to healthy donors (**Fig. S5D**). OGT or RBM33 overexpression or knockdown did not significantly alter the mRNA expression of the other (**Figs. S5E–S5H**).

We next investigated whether OGT and RBM33 physically interact. Co-immunoprecipitation identified an OGT–RBM33 complex, and molecular docking predicted OGT binding to the RBM33 C-terminal region (**Figs. 5D and 5E**). OGT overexpression increased RBM33 O-GlcNAcylation (**Fig. 5F**), while RNase A did not disrupt their interaction or RBM33 modification (**Figs. 5G and 5H**). Among eight predicted sites, S723A most strongly reduced RBM33 O-GlcNAcylation (**Figs. 5I–5K**).

### The OGT-RBM33 axis promotes nuclear-to-cytoplasmic redistribution of HMGB1 mRNA

To identify potential RBM33 RNA targets, we analyzed RNAct-predicted transcripts by Gene Ontology (GO) enrichment. A chemotaxis-related module included HMGB1 (**Fig. 6A**). HMGB1 is a damage-associated molecular pattern (DAMP) protein with established roles in sterile inflammation and fibrosis. Single-cell RNA-seq analysis showed that HMGB1 is expressed in multiple hepatic cell populations, including cholangiocytes (**Fig. S6A**). Notably, RBM33 overexpression did not significantly alter total HMGB1 mRNA abundance (**Fig. S6B**).

**Figure 6.**
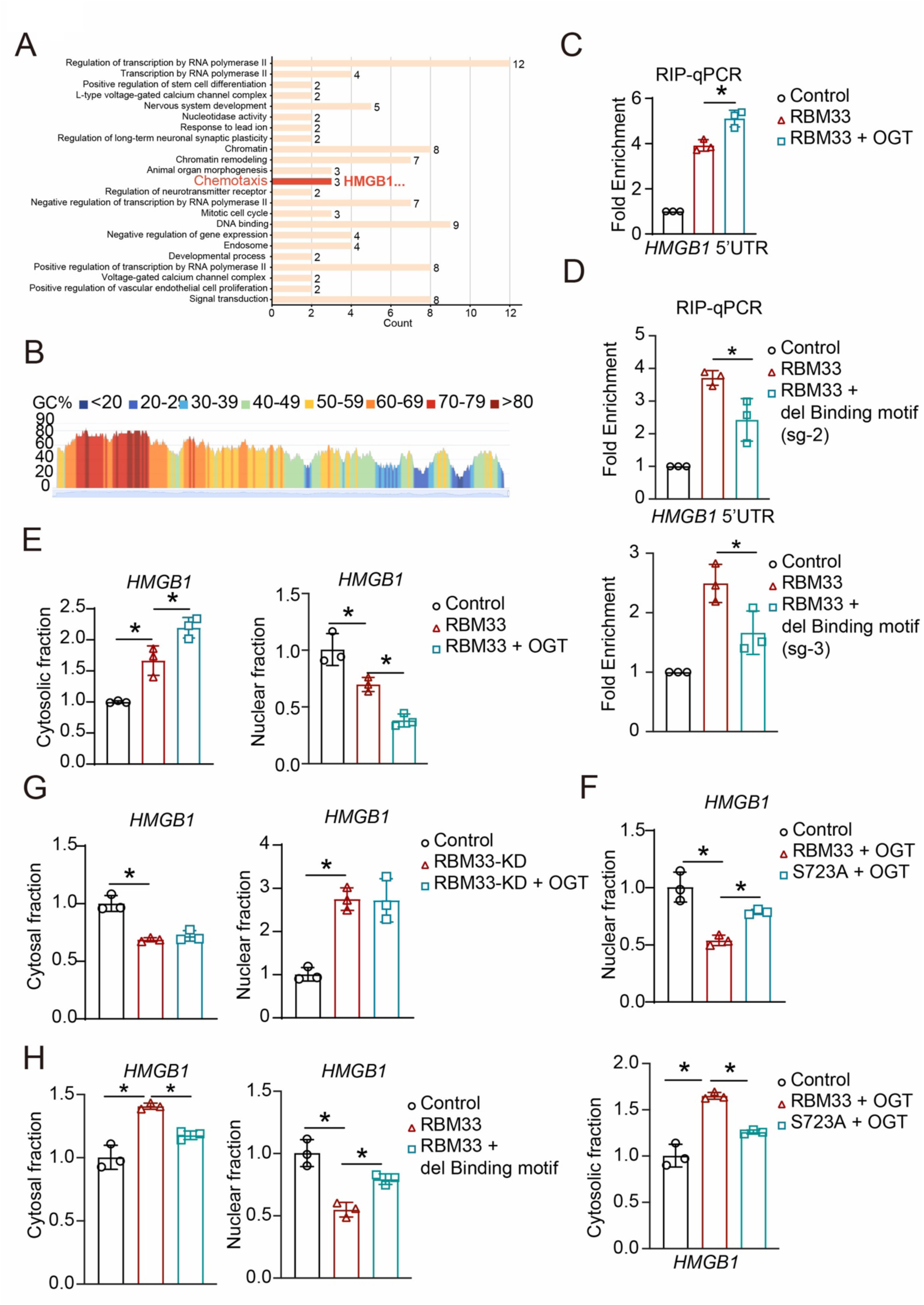
The OGT-RBM33 axis promotes nuclear-to-cytoplasmic redistribution of HMGB1 mRNA. (A) GO analysis of potential RBM33 targets. (B) Analysis of GC content across the human HMGB1 5′ UTR. (C-D) RIP-qPCR assay identifying RNA binding enrichment in the immunoprecipitated fraction. (E) Relative levels of HMGB1 mRNA in the cytosolic and nuclear fractions of cells transfected with control, RBM33, or RBM33 plus OGT expression constructs. (F) Relative levels of HMGB1 mRNA in the nuclear and cytosolic fractions of cells transfected with control, wild-type RBM33 plus OGT, or RBM33 S723A mutant plus OGT expression constructs. (G) Relative levels of HMGB1 mRNA in the cytosolic and nuclear fractions of control cells and RBM33-knockdown cells with or without OGT overexpression. (H) Relative levels of HMGB1 mRNA in the cytosolic and nuclear fractions of control cells, cells overexpressing RBM33, and cells overexpressing RBM33 with deletion of the candidate RBM33-binding motif in the HMGB1 5′UTR.

Previous studies have implicated RBM33 in the regulation of transcripts containing GC-rich elements [8]. Sequence analysis of the HMGB1 5′ UTR identified a GC-rich region consistent with the reported RNA-binding preference of RBM33 (**Fig. 6B**). To determine whether RBM33 associates with HMGB1 mRNA, we performed RNA immunoprecipitation followed by qPCR (RIP-qPCR). RBM33 overexpression enriched HMGB1 mRNA relative to control, and OGT co-expression further enhanced this enrichment (**Fig. 6C**). To further investigate whether RBM33-mediated regulation of HMGB1 depends on its binding site within the HMGB1 5′ untranslated region (5′UTR), we employed a CRISPR/Cas9-based strategy to selectively delete the RBM33-binding region. Two pairs of single-guide RNAs (sgRNAs) were designed to target sequences flanking the identified binding site, with the left and right sgRNAs linked to GFP and mCherry fluorescent reporters, respectively. Genomic PCR revealed shorter products with both HMGB1-targeting sgRNA pairs (sgL2R2 and sgL3R3) than with control sgRNAs (sgRosa), consistent with deletion of the targeted region (**Fig. S6C**). GFP⁺/mCherry⁺ cells were enriched by fluorescence-activated cell sorting (FACS) and subjected to control or RBM33 overexpression (**Fig. S6D**). Deletion of the candidate GC-rich motif using either sgRNA pair reduced HMGB1 mRNA enrichment in RBM33 RIP assays (**Fig. 6D**), supporting a sequence-dependent association between RBM33 and HMGB1 mRNA.

Nuclear–cytoplasmic fractionation and qPCR showed that RBM33 increased cytoplasmic and decreased nuclear HMGB1 mRNA; OGT co-expression enhanced these changes (**Fig. 6E**). To assess the contribution of S723, we compared wild-type RBM33 with S723A. The mutation attenuated OGT-dependent HMGB1 mRNA redistribution (**Fig. 6F**). Conversely, RBM33 knockdown increased nuclear and reduced cytoplasmic HMGB1 mRNA, and OGT overexpression failed to reverse these changes (**Figs. 6G and S6E**). Consistent with the requirement of the GC-rich motif for RBM33 binding, deletion of this motif also altered the subcellular distribution of HMGB1 mRNA, increasing its nuclear fraction while reducing its cytoplasmic fraction (**Fig. 6H**).

### Cytoplasmic localization and extracellular abundance of HMGB1 protein are increased during cholestatic injury

We next examined HMGB1 at the protein level. Cholangiocyte HMGB1 staining shifted from predominantly nuclear in controls toward the cytoplasm in PSC, PBC, and BDL livers (**Figs. 7A and 7B**), indicating altered subcellular distribution of HMGB1 protein under cholestatic conditions. Serum HMGB1 levels were significantly elevated in BDL mice compared with sham controls (**Fig. 7C**). To further examine the association of OGT and RBM33 with HMGB1 protein localization, we performed immunofluorescence analysis in HUCCT1 cells, a human cholangiocarcinoma cell line used for its amenability to ectopic expression and imaging. HMGB1 was predominantly nuclear in control cells, whereas overexpression of OGT or RBM33 increased cytoplasmic staining, with the greatest increase following their co-expression (**Fig. 7D**). To determine whether these changes were accompanied by altered extracellular HMGB1 abundance, we measured HMGB1 levels in the culture medium by ELISA. OGT or RBM33 overexpression increased extracellular HMGB1, with the greatest increase following their co-expression (**Fig. 7E**). We next examined whether the GC-rich motif required for RBM33 binding to HMGB1 mRNA was also associated with these protein-level changes. Motif deletion attenuated RBM33-induced cytoplasmic HMGB1 staining and reduced extracellular HMGB1 in the corresponding culture medium (**Figs. 7F and 7G**).

**Figure 7.**
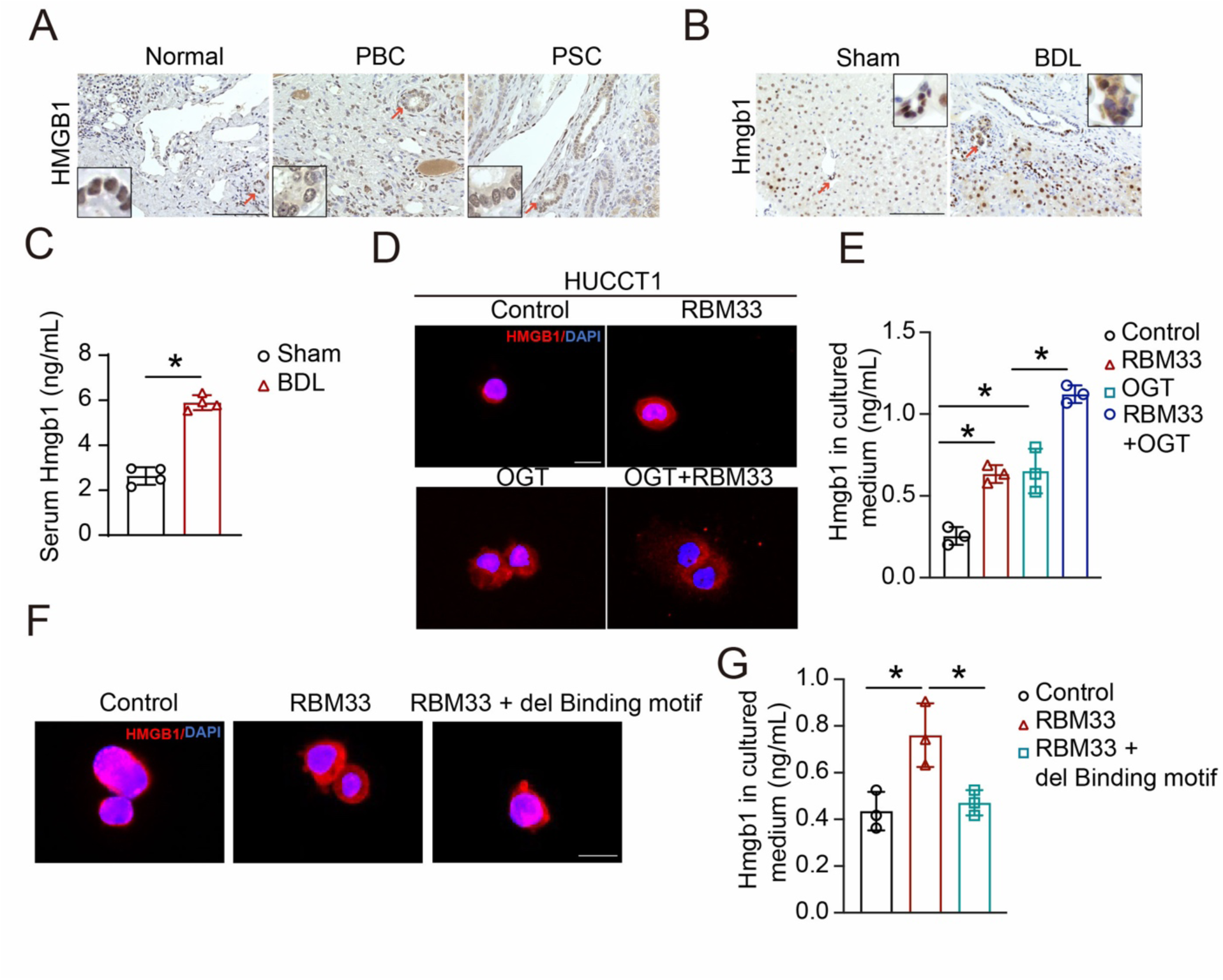
Cytoplasmic localization and extracellular abundance of HMGB1 protein are increased during cholestatic injury. (A) Immunohistochemical staining images of HMGB1 in liver sections of the indicated groups of human subjects. Scale bars, 100 μm. n = 6 per group. (B) Immunohistochemical staining images of HMGB1 in liver sections of indicated groups of mice. n = 4 mice per group. Scale bars, 100 μm. (C) ELISA analysis of serum collected from BDL-treated mice. n = 4 mice per group. (D) Immunofluorescence staining images of HMGB1 in HUCCT1 cells. Scale bars, 100 μm. (E) ELISA analysis of conditioned medium collected from cells. (F) Immunofluorescence staining images of HMGB1 in HUCCT1 cells. Scale bars, 100 μm. (G) ELISA analysis of conditioned medium collected from cells.

Together, these findings show that OGT/RBM33 expression and the RBM33-binding GC-rich element in HMGB1 mRNA are associated with changes in HMGB1 protein localization and extracellular abundance.

### Cholangiocyte-derived HMGB1 contributes to O-GlcNAcylation-driven portal fibroblast activation

To examine the functional consequence of HMGB1 on portal fibroblasts, we treated primary portal fibroblasts with recombinant HMGB1. HMGB1 activated ERK and AKT signaling (**Fig. 8A**), consistent with a previously described mechanism in hepatic stellate cells [11]. HMGB1 also increased Sma, Col1a1, and Pai1 mRNA expression and collagen deposition (**Figs. 8B and 8C**).

**Figure 8.**
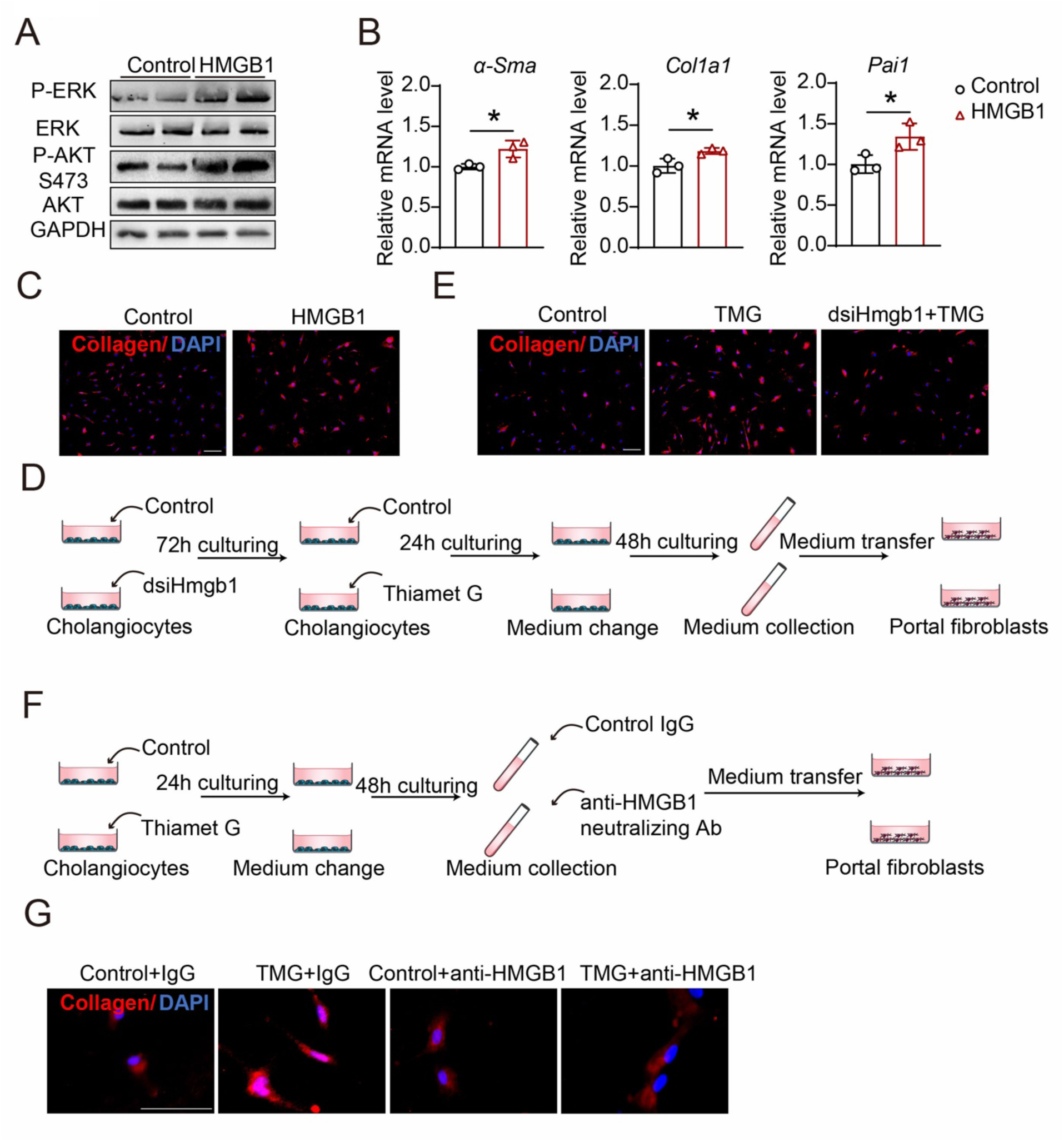
Cholangiocyte-derived HMGB1 contributes to O-GlcNAcylation-driven portal fibroblast activation. (A) Representative western blots for ERK and AKT in primary portal fibroblasts that were treated with HMGB1. (B) Relative mRNA levels of fibrosis-related genes in the portal fibroblasts. (C) Immunofluorescence staining images of Collagen in portal fibroblasts. Scale bars, 100 μm. (D) The schematic diagram of communication between cholangiocytes and portal fibroblasts. (E) Representative images of IF staining against Collagen in portal fibroblasts. Scale bar: 100 μm. (F) The schematic diagram of communication between cholangiocytes and portal fibroblasts. (G) Representative images of IF staining against Collagen in portal fibroblasts. Scale bar: 100 μm.

To test whether HMGB1 mediates the profibrogenic effects of enhanced O-GlcNAcylation in cholangiocytes, we performed two complementary rescue experiments by blocking HMGB1 production in cholangiocytes or neutralizing extracellular HMGB1. First, Hmgb1 was knocked down in cholangiocytes before treatment with the OGA inhibitor TMG to enhance O-GlcNAcylation (**Figs. 8D and S7A**). Conditioned medium from these cholangiocytes was then transferred to portal fibroblasts. Compared with TMG-treated control knockdown cholangiocytes, Hmgb1-knockdown cholangiocytes induced less collagen expression in portal fibroblasts (**Fig. 8E**). Second, conditioned medium from TMG-treated cholangiocytes was applied to portal fibroblasts in the presence of an HMGB1-neutralizing antibody or an IgG control. HMGB1 neutralization reduced collagen expression relative to the IgG control, further supporting the contribution of extracellular HMGB1 to this response (**Figs. 8F and 8G**).

Together, these findings provide complementary genetic and extracellular neutralization evidence that cholangiocyte-derived HMGB1 contributes to O-GlcNAcylation-driven activation of portal fibroblasts.

## Discussion

This study identifies an OGT–RBM33–HMGB1 axis linking cholangiocyte O-GlcNAcylation to HMGB1 mRNA redistribution and portal fibroblast activation. Human data and cholangiocyte-specific genetic and murine injury models support a role for OGT in cholestatic fibrosis. Mechanistically, OGT enhances RBM33 O-GlcNAcylation and association with HMGB1 mRNA, while extracellular HMGB1 promotes portal fibroblast activation.

### *O-*GlcNAc signaling in liver physiology and disease

Protein O-GlcNAcylation regulates normal liver physiology and is dysregulated in liver disease [15, 16]. This modification of signaling proteins, transcription factors, and metabolic enzymes regulates signaling, gene expression, and protein degradation [5]. OGT regulates hepatic insulin and glucagon signaling [17-19]. OGT negatively regulates insulin signaling, and its hyperactivation contributes to hepatic insulin resistance [19]. The OGT/HCF-1/FOXO1 pathway mediates nutritional regulation of gluconeogenesis [17], and the CaMKII/OGT/ULK1 cascade mediates glucagon-induced liver autophagy [18]. Remarkably, liver-specific OGT deletion leads to hepatocellular necroptosis, massive inflammation, and rapid progression to liver fibrosis [20]. The subsequent study identified the OGT–TFF2 axis as a mediator of hepatocyte–immune cell crosstalk, linking hepatocyte OGT deficiency to TFF2-driven CD4⁺ T-cell responses and MASH progression [7].

### OGT as a metabolic sensor in cholestatic cholangiocytes

The selective upregulation of OGT — but not OGA — in cholestatic cholangiocytes suggests that net O-GlcNAcylation is increased through enhanced substrate supply rather than reciprocal suppression of the opposing enzyme. OGT uses UDP-GlcNAc, the end product of the hexosamine biosynthetic pathway (HBP), linking O-GlcNAcylation to cellular nutrient status [5, 15, 16]. Cholestasis is associated with profound biliary metabolic reprogramming, including bile acid–induced ER stress [21, 22], mitochondrial dysfunction [23, 24], and alterations in glucose [25, 26] and glutamine metabolism [27]. We speculate that bile acid accumulation in cholestatic cholangiocytes increases HBP flux and UDP-GlcNAc availability, thereby elevating OGT activity. Whether specific bile acid species directly activate the HBP in cholangiocytes, and which transcription factors drive OGT gene upregulation in this context, are important questions for future investigation.

Although OGT and HMGB1 are broadly expressed across hepatic cell types, our data support a role for cholangiocyte OGT–RBM33–HMGB1 signaling in cholestatic injury. OGT and RBM33 were enriched in cholangiocytes from PSC and PBC livers, cholangiocyte-specific OGT overexpression promoted periductal fibrosis, and altered HMGB1 localization was observed in cholangiocytes from human and BDL livers. Our laboratory has previously demonstrated that hepatocyte OGT regulates insulin signaling, gluconeogenesis, and autophagy [18-20], that liver-specific OGT deletion induces hepatocellular necroptosis and rapid fibrosis progression, and that O-GlcNAcylation restrains hepatic stellate cell activation [20, 28]. The present findings extend this framework to the biliary compartment and establish that cholangiocyte-specific OGT activity drives a qualitatively distinct pro-fibrotic program centered on post-transcriptional mRNA regulation rather than the transcriptional and metabolic mechanisms identified in hepatocytes.

### RBM proteins in hepatic RNA regulation and disease

Studies of other RNA-binding motif proteins have established important roles for post-transcriptional regulation in liver physiology and disease. In mouse liver, RBM47 and A1CF regulate APOBEC1-dependent C-to-U RNA editing, including editing of apolipoprotein B transcripts. Combined hepatic deletion of Rbm47 and A1cf eliminates apoB RNA editing, demonstrating their functional contribution to hepatic RNA processing [29]. RBM15 has also been implicated in metabolic liver disease through m⁶A-dependent regulation of RNF5 expression and subsequent control of ROCK1 protein abundance [30]. These findings illustrate how RBM proteins influence hepatic biology through distinct mechanisms of RNA regulation.

### RBM33 as a post-transcriptional effector of O-GlcNAcylation

The identification of RBM33 as a direct OGT substrate positions O-GlcNAcylation as a post-transcriptional regulatory mechanism in cholestasis. RBM33 was recently shown to promote the nuclear export of transcripts containing GC-rich 5′ elements, including the cytoplasmic long non-coding RNA NORAD [8], and to participate in ALKBH5-mediated m6A demethylation of a subset of mRNA targets [9]. Our data extend the functional repertoire of RBM33 to include HMGB1 mRNA regulation in a disease-relevant cellular context and establish for the first time that its RNA-binding activity is regulated post-translationally by O-GlcNAcylation.

S723 is an important residue for RBM33 O-GlcNAcylation and function. Its position between the coiled-coil and RRM domains may permit regulation of RNA binding. Structural studies and mass spectrometry are needed to validate S723 O-GlcNAcylation and its relationship with PSC and PBC severity.

### HMGB1 as a cholangiocyte-derived paracrine fibrogenic signal

HMGB1 is a nuclear DAMP protein that, upon cytoplasmic accumulation and secretion, activates TLR4 and RAGE receptors on target cells to drive sterile inflammation and fibrogenesis [31-33]. Prior work has established that extracellular HMGB1 engages RAGE on hepatic stellate cells to activate MEK1/2–ERK1/2 and PI3K–AKT signaling and promote collagen type I production [11]. Our data extend this paradigm to portal fibroblasts, a major fibrogenic cell population in PSC and PBC [4, 34], and the identification of HMGB1 as a cholangiocyte-derived paracrine activator of portal fibroblasts provides a direct cellular mechanism linking biliary injury to periductal matrix remodeling.

### Therapeutic implications

The OGT–RBM33–HMGB1 axis identified here highlights several potential therapeutic opportunities for cholestatic liver fibrosis, with possible relevance to PSC and PBC. First, OGT inhibition attenuated fibrosis in both BDL and ANIT models, supporting further development of OGT inhibitors with improved pharmacokinetic properties [35, 36], and our data provide a disease-specific mechanistic rationale for this effort. Second, cholangiocyte Hmgb1 knockdown and extracellular HMGB1 neutralization attenuated portal fibroblast activation, supporting HMGB1 as a potential target. Glycyrrhizin binds HMGB1 and has been used in chronic liver disease [37, 38]; however, glycyrrhizin is not HMGB1-selective and has additional anti-inflammatory and FXR-modulating activities, so selective HMGB1-directed agents will be required to test this axis therapeutically. Third, serum HMGB1 was significantly elevated in BDL mice, raising the possibility that circulating HMGB1 may serve as a biomarker of cholangiocyte-associated fibrogenic activity. Whether these therapeutic and biomarker implications extend to human PSC and PBC will require validation in chronic disease models and prospective patient cohorts.

### Limitations

Several limitations of the present study should be acknowledged. BDL and ANIT model acute obstructive and toxic biliary injury and do not reproduce the chronic, multifocal, immune-mediated course of PSC or PBC; in addition, OSMI-4 was administered from day 1 after BDL and day 2 after ANIT, a preventive rather than therapeutic regimen, so efficacy against established fibrosis remains untested. A single endpoint (day 7) was analysed, which captures the initiation of ductular and fibrogenic responses rather than the full fibrotic cascade. The human cohort was drawn from end-stage explant tissue, was male-predominant, and is therefore not representative of the sex distribution of PBC. Prospective validation in larger, well-characterized patient cohorts with serial fibrosis staging is needed. The identity of the HMGB1 receptor(s) mediating portal fibroblast activation was not directly determined in this study; both TLR4 and RAGE are plausible candidates, and receptor-specific blockade experiments will be important to delineate the downstream signaling pathway in portal fibroblasts specifically. Although OGT-RBM33 promoted the nuclear-to-cytoplasmic redistribution of HMGB1 mRNA, our data do not establish that this process directly accounts for the altered subcellular localization or increased extracellular abundance of HMGB1 protein observed during cholestatic injury. HMGB1 protein trafficking and extracellular release are subject to additional regulatory mechanisms that were not addressed in the present study. Furthermore, additional in vivo pharmacological and genetic studies will be important to further validate HMGB1-dependent mechanism.

### Conclusion

In summary, this study defines an OGT–RBM33–HMGB1 signaling axis in which metabolic O-GlcNAcylation of RBM33 at S723 regulates the nuclear-to-cytoplasmic redistribution of HMGB1 mRNA in cholangiocytes. In parallel, extracellular HMGB1 functions as a paracrine activator of portal fibroblasts and contributes to OGT-driven cholestatic fibrosis. These findings establish a previously unrecognized link between nutrient-sensing O-GlcNAcylation, RNA-binding protein-mediated mRNA subcellular regulation, and cholangiocyte–portal fibroblast communication in cholestatic liver fibrosis and identify the OGT–RBM33–HMGB1 axis as a candidate therapeutic target for cholestatic liver fibrosis, with relevance to PSC and PBC.

## Abbreviations

5′ UTR: 5′ untranslated region
ALP: alkaline phosphatase
ALT: alanine aminotransferase
ANIT: α-naphthyl isothiocyanate
AST: aspartate aminotransferase
BDL: bile duct ligation
CCA: cholangiocarcinoma
CK19: cytokeratin 19
CM: conditioned medium
DAMP: damage-associated molecular pattern
ELISA: enzyme-linked immunosorbent assay
ER: endoplasmic reticulum
ERK: extracellular signal-regulated kinase
FACS: fluorescence-activated cell sorting
FGF2: fibroblast growth factor 2
GC: guanine–cytosine
GFP: green fluorescent protein
GO: Gene Ontology
HBP: hexosamine biosynthetic pathway
HMGB1: high-mobility group box 1
HSC: hepatic stellate cell
IACUC: Institutional Animal Care and Use Committee
IgG: immunoglobulin G
KO: knockout
mRNA: messenger RNA
NPC: non-parenchymal cell
OGA: O-GlcNAcase
OGT: O-GlcNAc transferase
O-GlcNAc: O-linked N-acetylglucosamine
OE: overexpression
PBC: primary biliary cholangitis
PSC: primary sclerosing cholangitis
qPCR: quantitative polymerase chain reaction
RAGE: receptor for advanced glycation end products
RBM33: RNA-binding motif protein 33
RIP-qPCR: RNA immunoprecipitation followed by quantitative polymerase chain reaction
RNA-seq: RNA sequencing
sgRNA: single-guide RNA
TCGA: The Cancer Genome Atlas
TGF-β: transforming growth factor beta
TLR4: Toll-like receptor 4
TMG: Thiamet-G
UDP-GlcNAc: uridine diphosphate N-acetylglucosamine
WT: wild type
α-SMA: alpha-smooth muscle actin.

## Financial support statement

This work was funded by NIH (DK137467 and DK089098 to X.Y.). L.Z. was supported by the American Cancer Society Postdoctoral Fellowship Award (award No. PF-23-1076613-01-TBE). This project was supported in part by the Yale Liver Center award NIH P30 DK034989 Cellular & Molecular Core. The core assisted with selected cell-based experiments. The funder had no role in the study design, interpretation of the data, writing of the manuscript, or decision to submit the manuscript for publication. The other funders had no role in the study design, data collection and analysis, interpretation of the data, writing of the manuscript, or decision to submit the manuscript for publication.

## Author contributions

Lei Zhang and Xiaoyong Yang conceived the study and participated in the overall design, supervision, and coordination of the study. Lei Zhang, Man Mohan Shrestha, Shi-ying Cai and Cuijuan Han performed most experiments. Lauren Malouin participated in animal studies. Lei Zhang and Xiaoyong Yang wrote the manuscript. James L. Boyer, Shi-ying Cai, Mario Strazzabosco and Eric Wang provided suggestions, resources and critical reading. All authors read and approved the manuscript.

## Data availability statement

The data, analytical methods, and research materials supporting the findings of this study are available from the corresponding author upon reasonable request.

## Ethics approval

Liver specimens were acquired from the Liver Tissue Cell Distribution System at the University of Minnesota (funded by National Institutes of Health Contract # HSN276201200017C). The clinical research was in compliance with the ethical principles of the Declaration of Helsinki. Detailed demographic and clinical characteristics of the patients with PSC and PBC are summarized in Supplementary Table 1.

## Conflict of interest statement

The authors declare that they have no competing interests.

## Notes

### Competing Interest Statement

The authors have declared no competing interest.

