## Supplementary files for "RBM33 O-GlcNAcylation guides nuclear export of *HMGB1* mRNA to drive liver fibrosis"

### RBM33 O-GlcNAcylation redirects *HMGB1* mRNA to drive cholestatic liver fibrosis


#### Contents


Supplementary Methods

Supplementary Figures and Figure Legends: Figs. S1–S7

Supplementary Table: Table S1

References

### Supplementary Methods

#### Statistical analysis

Investigators were aware of group allocation during animal experiments. Histopathological scoring was subsequently performed independently by an experienced liver pathologist blinded to group allocation. Other outcome assessments were not blinded. In vitro cell experiments were not randomized. No prospective power calculation was performed. Sample sizes were determined by the availability of animals and specimens, and the number of biological replicates is specified in each figure legend. For animal and human tissue studies, biological replicates represent independent animals and individual donors, respectively. For cell experiments, biological replicates represent independently performed experiments or independent primary-cell preparations, as specified in the figure legends. Where technical replicates were included, their measurements were averaged within each biological replicate before statistical analysis. Data are presented as mean ± standard deviation (SD), unless otherwise specified. Comparisons between two independent groups were performed using a two-sided unpaired Student’s t test. For comparisons among multiple groups, one-way analysis of variance (ANOVA) was followed by Bonferroni’s multiple comparisons test when the assumption of equal variances was met, or Tamhane’s T2 test when variances were unequal. For non-normally distributed data, the Kruskal–Wallis test was followed by Dunn’s multiple comparisons test with Bonferroni correction. Histopathological scores between two independent groups were compared using a two-sided Mann–Whitney U test. Pearson’s correlation coefficient was used to assess correlations where specified in the figure legends. Values of $P < 0.05$ were considered significant.

#### Animal experimental design and ARRIVE-related methodological information

Mice were acclimated to the animal facility for at least 7 days before the experiments. For cholangiocyte-specific *Ogt* overexpression experiments, Rosa26-STOP^flox-rOGT mice were crossed with KRT19-CreERT mice to generate Rosa26-STOP^flox-rOGT;KRT19-CreERT mice. To induce cholangiocyte-specific recombination, mice received tamoxifen by intraperitoneal injection once daily for 5 consecutive days. After a 7-day waiting period, mice were subjected to BDL or sham surgery. Control mice received vehicle treatment or genotype-matched control treatment as indicated in the experimental scheme. For cholangiocyte-specific Ogt deletion, Ogt-flox mice were crossed with KRT19-CreERT mice to generate Ogt-flox;KRT19-CreERT mice, and tamoxifen was administered on the same schedule. Because Ogt is X-linked, the genotypes used were Ogt-flox/Y males and littermate Cre-negative controls.

Bile duct ligation or sham surgery was performed using standard aseptic surgical procedures. For BDL, the common bile duct was exposed, double-ligated, and transected between the ligatures. Sham-operated mice underwent laparotomy and bile duct exposure without ligation. Mice were monitored daily after surgery and euthanized 7 days after BDL or sham surgery for collection of serum and liver tissues.

For pharmacological OGT inhibition in the BDL model, OGT-OE mice were subjected to BDL on day 0 and treated with OSMI-4 at 50 mg/kg by intraperitoneal injection once daily from day 1 to day 6 after BDL. Vehicle-treated BDL mice served as controls. Mice were euthanized on day 7 after BDL for serum and liver tissue collection.

For the ANIT-induced cholestatic liver injury model, OGT-OE mice were orally administered 100 µL of ANIT dissolved in soybean oil at 12 mg/mL once daily for two consecutive days. Two days after ANIT administration, mice were treated with OSMI-4 at 50 mg/kg by intraperitoneal injection once daily for five consecutive days. Mice were monitored daily throughout the experiment and euthanized on day 7 for collection of serum and liver tissues.

For all *in vivo* experiments, the experimental unit was an individual mouse. For *in vitro* experiments, the experimental unit was an independently treated cell culture sample or biological replicate. The main animal experiments compared sham versus BDL mice, WT versus cholangiocyte-specific Ogt-overexpressing mice, vehicle- versus OSMI-4-treated mice and ANIT-treated mice with or without OSMI-4. Control groups included sham-operated mice, vehicle-treated mice, and genotype-matched controls as appropriate.

A total of 75 mice were used across all in vivo experiments. The exact number of mice or biological replicates used for each experiment is indicated in the figure legends. No formal a priori sample size calculation was performed. Sample sizes were determined based on prior experience with BDL and ANIT models, pilot experiments, availability of animals, and commonly used group sizes in comparable mechanistic animal studies.

The inclusion and exclusion criteria were not established before the experiments. Animals were included in the analysis if they completed the assigned experimental procedure and reached the planned experimental endpoint. Animals were excluded only if they died before the planned endpoint, experienced technical failure of the surgical or treatment procedure, or if serum or tissue samples were lost or unsuitable for analysis because of poor sample quality. For data analysis, negative values resulting from technical failure and Prism-identified outliers were excluded only when attributable to poor sample quality or sample loss during processing. The numbers of animals or data points excluded and the reasons for exclusion were as follows: BDL group: 7 due to death; BDL group: 3 due to technical failure. No animals or data points were excluded solely on the basis of experimental group or expected biological outcome.

For in vivo experiments, mice were first grouped according to genotype and then randomly assigned to treatment or control groups using random numbers before the start of the experiment. All experiments used male mice aged 10-12 weeks at the time of surgery or first treatment. Littermate controls were used when possible to minimize genetic background-related variability. Cage location and order of sample collection were not formally randomized.

Investigators were aware of group allocation during animal procedures, treatment administration, sample collection, and data analysis. Histopathological scoring was the exception: all histological scores (necrosis, inflammation, bile duct proliferation, and fibrosis) were assigned independently by an experienced liver pathologist who was blinded to group allocation. All other outcome assessments were not blinded. *In vitro* experiments were not randomized, and investigators were not blinded to treatment groups.

The primary outcome measures for the *in vivo* studies were liver fibrosis, cholestatic liver injury, and cholangiocyte expansion. Liver fibrosis was assessed by Sirius Red staining, expression of fibrotic genes including Col1a1, Sma, and Pai1, and protein levels of α-SMA. Liver injury was assessed by serum ALT and AST levels and H&E histology. Cholangiocyte expansion was assessed by CK19 immunostaining and CK19 protein expression.

Secondary outcome measures included OGT expression, global O-GlcNAcylation, RBM33 O-GlcNAcylation, HMGB1 subcellular localization, serum HMGB1 levels, HMGB1 mRNA nuclear-cytoplasmic distribution, portal fibroblast proliferation, apoptosis-related gene expression, ERK and AKT activation, and collagen deposition in portal fibroblasts. For hypothesis-testing animal experiments, fibrosis-related histological and molecular readouts were used as the main biological endpoints. Because no formal a priori sample size calculation was performed, no single outcome measure was used to determine sample size.

#### Cholangiocyte Isolation

Detailed procedures have been described previously [1, 2] and are briefly summarized below. Mouse livers were perfused via the inferior vena cava with 50 mL of solution A (140 mM NaCl, 5.4 mM KCl, 0.8 mM $Na_2HPO_4$, 25 mM HEPES, 0.5 mM EGTA, 1 mM $MgCl_2$, pH 7.4) at 37 °C, followed by 30 mL of solution B (140 mM NaCl, 5.4 mM KCl, 0.8 mM $Na_2HPO_4$, 25 mM HEPES, 5 mM $CaCl_2$, 0.5 mg/mL collagenase II, pH 7.4). After perfusion, livers were mechanically dissociated, gently shaken, and microdissected to remove adherent parenchymal cells, leaving the intact biliary tree. The biliary tree was finely minced and digested in RPMI containing 0.32 mg/mL collagenase XI, 0.4 mg/mL hyaluronidase, and 40 U/mL DNase I at 37 °C for 60 min with shaking. The resulting digest was passed through a 70-μm strainer and washed three times with RPMI to obtain a single-cell suspension. Cholangiocytes were purified by immunomagnetic isolation using an anti-EpCAM antibody (G8.8) followed by Dynabeads Protein G incubation, with each step performed for 45 min at 4 °C. After washing, $EpCAM^+$ cholangiocytes were collected using a magnetic separator, and cell purity was confirmed by cytokeratin-19

(CK19) staining. Primary cholangiocytes were obtained from at least three independent cell preparations.

#### RNA immunoprecipitation (RIP)-qPCR

RNA immunoprecipitation (RIP) was performed using the RIP Kit (Cell Signaling Technology, Danvers, MA, #91820S) according to the manufacturer’s instructions. Briefly, cells were harvested and lysed in RIP lysis buffer supplemented with protease inhibitor and RNase inhibitor. After centrifugation, the clarified lysates were incubated with magnetic beads pre-coupled with the indicated antibody or normal IgG control at 4°C overnight with gentle rotation. The immunoprecipitated RNA-protein complexes were then washed sequentially with the kit-provided wash buffers to remove nonspecific binding. RNA was subsequently extracted from the precipitated complexes and purified according to the manufacturer’s protocol. Purified RNA was reverse-transcribed into cDNA using a reverse transcription kit, and enrichment of target RNAs was analyzed by quantitative PCR (qPCR). The RIP-qPCR signals were normalized to input RNA, and IgG was used as the negative control.

#### Enzyme-linked immunosorbent assay (ELISA)

HMGB1 levels in serum were measured using a commercial ELISA kit (Proteintech, Rosemont, IL, USA; catalog no. KE00343) according to the manufacturer’s instructions. Briefly, samples and standards were added to antibody-coated plates and incubated, followed by sequential incubation with detection antibody and HRP-conjugated secondary antibody. After TMB substrate development and reaction termination, absorbance was measured at 450 nm. HMGB1 concentrations were calculated based on the standard curve.

#### Nuclear and Cytoplasmic RNA Fractionation and RT-qPCR

Nuclear and cytoplasmic RNA were isolated using the PARIS™ Kit (Thermo Fisher Scientific, Waltham, MA, USA; catalog no. AM1921) according to the manufacturer’s instructions. Briefly, cultured cells were harvested and fractionated using the kit-provided cell fractionation buffer to separate cytoplasmic and nuclear fractions. RNA was then extracted independently from each fraction following the standard PARIS™ protocol. Purified RNA was reverse-transcribed into cDNA using a reverse transcription kit, and quantitative PCR was performed to determine the relative abundance of target transcripts in the nuclear and cytoplasmic compartments. Gene expression was normalized to the indicated internal controls.

#### Immunofluorescence staining

Cells were seeded on glass coverslips and fixed with 4% paraformaldehyde for 15 min at room temperature. After permeabilization with 0.1% Triton X-100 for 10 min, cells were blocked with 5% bovine serum albumin (BSA) for 1 h and then incubated with the primary antibody overnight at 4°C. After washing with PBS, cells were incubated with the appropriate fluorescent secondary antibody for 1 h at room temperature in the dark. Nuclei were counterstained with DAPI. Coverslips were mounted onto glass slides with antifade mounting medium and images were captured using a fluorescence microscope.

#### Public databases and bioinformatic analysis

Publicly available transcriptomic and bioinformatic databases were used for data mining and expression analyses in this study. A publicly available gene expression microarray dataset containing liver samples from patients with PSC and PBC was obtained from the Gene Expression Omnibus (GEO) database under accession number GSE159676. Single-cell RNA-seq datasets were analyzed using the CellxGene platform (https://cellxgene.cziscience.com/). Correlation analyses in cholangiocarcinoma were performed using the LinkedOmics database (https://www.linkedomics.org/) and validated through the GEPIA platform (http://gepia.cancer-pku.cn/). Prediction of RBM33-associated RNA targets was performed using the RNAct database (https://rnact.tartaglialab.com/). Gene Ontology (GO) enrichment analyses were subsequently conducted based on the predicted target gene sets.

#### Supplementary data

### Fig S1

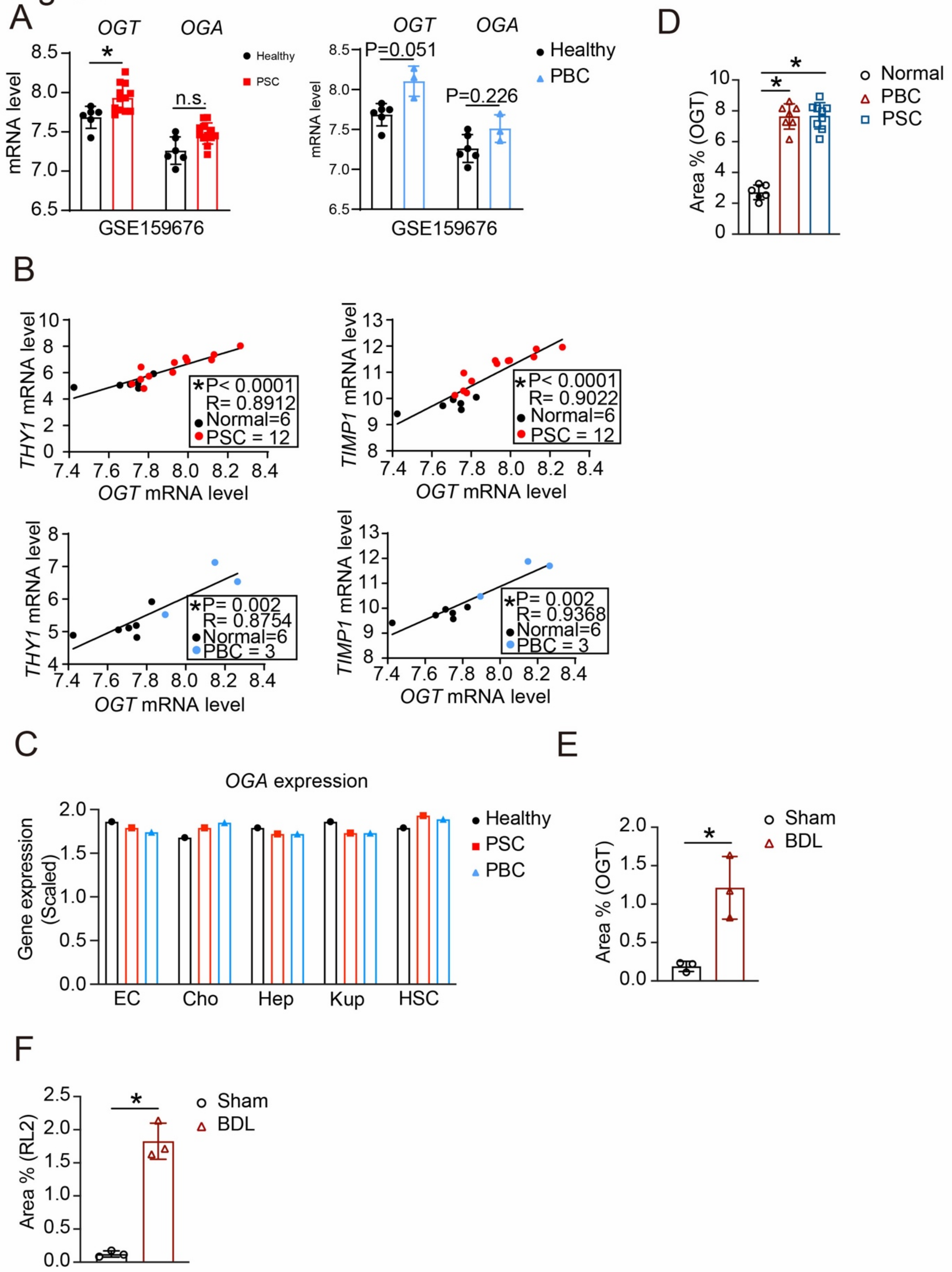


A
OGT
OGA
mRNA level
8.5
8.0
7.5
7.0
6.5
*
n.s.
Healthy
PSC
GSE159676
OGT
OGA
mRNA level
8.5
8.0
7.5
7.0
6.5
P=0.051
P=0.226
Healthy
PBC
GSE159676
B
THY1 mRNA level
10
8
6
4
2
0
7.4 7.6 7.8 8.0 8.2 8.4
OGT mRNA level
*P< 0.0001
R= 0.8912
Normal=6
PSC = 12
TIMP1 mRNA level
13
12
11
10
9
8
7.4 7.6 7.8 8.0 8.2 8.4
OGT mRNA level
*P< 0.0001
R= 0.9022
Normal=6
PSC = 12
THY1 mRNA level
8
7
6
5
4
7.4 7.6 7.8 8.0 8.2 8.4
OGT mRNA level
*P= 0.002
R= 0.8754
Normal=6
PBC = 3
TIMP1 mRNA level
13
12
11
10
9
8
7.4 7.6 7.8 8.0 8.2 8.4
OGT mRNA level
*P= 0.002
R= 0.9368
Normal=6
PBC = 3
C
OGA expression
Gene expression (Scaled)
2.0
1.5
1.0
0.5
0.0
EC
Cho
Hep
Kup
HSC
Healthy
PSC
PBC
D
Area % (OGT)
10
8
6
4
2
0
*
*
Normal
PBC
PSC
E
Area % (OGT)
2.0
1.5
1.0
0.5
0.0
*
Sham
BDL
F
Area % (RL2)
2.5
2.0
1.5
1.0
0.5
0.0
*
Sham
BDL

#### Figure S1

(A) Relative OGT and OGA mRNA levels in the livers of indicated groups from GSE159676.

(B) Pearson correlation analyses of the correlation between human OGT mRNA level and the mRNA levels of THY-1 and TIMP-1 in PSC and PBC from GSE159676.

(C) Expression profiling of OGA across major hepatic cell populations in public single-cell RNA-seq datasets.

(D) Representative quantification of the relative positive area of OGT immunohistochemical staining in liver tissues. n = 6-9 subjects/group.

(E) Representative quantification of the relative positive area of Ogt immunohistochemical staining in liver tissues. n = 3 mice per group.

(F) Representative quantification of the relative positive area of RL2 immunohistochemical staining in liver tissues. n = 3 mice per group.

### Fig S2

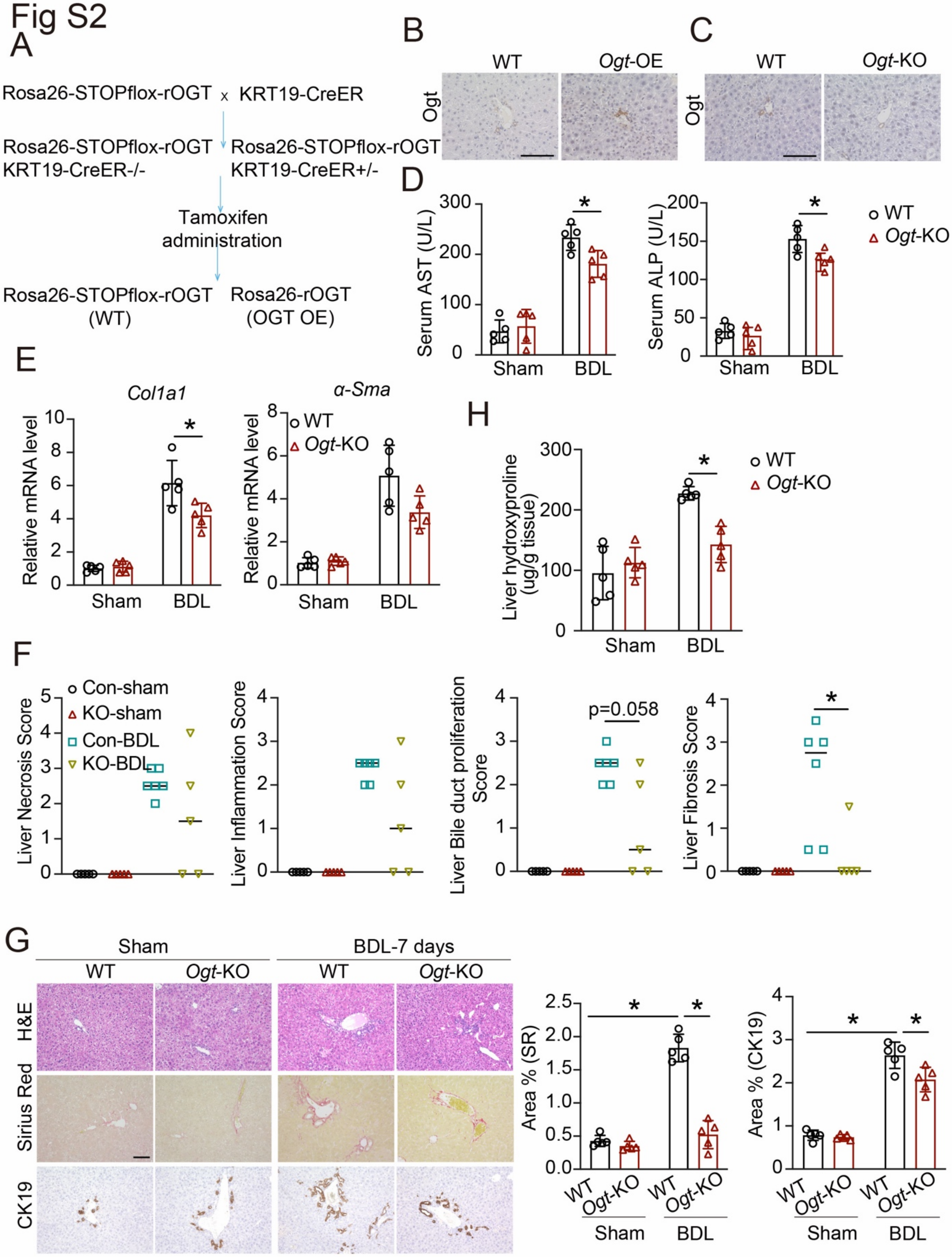

A
Rosa26-STOPflox-rOGT x KRT19-CreER
Rosa26-STOPflox-rOGT KRT19-CreER-/-
Rosa26-STOPflox-rOGT KRT19-CreER+/-
Tamoxifen administration
Rosa26-STOPflox-rOGT (WT)
Rosa26-rOGT (OGT OE)
B
WT
*Ogt*-OE
Ogt
C
WT
*Ogt*-KO
Ogt
D
Serum AST (U/L)
300
200
100
0
*
Sham
BDL
Serum ALP (U/L)
200
150
100
50
0
*
Sham
BDL
WT
*Ogt*-KO
E
*Col1a1*
Relative mRNA level
10
8
6
4
2
0
*
Sham
BDL
*α-Sma*
Relative mRNA level
8
6
4
2
0
WT
*Ogt*-KO
Sham
BDL
H
Liver hydroxyproline (ug/g tissue)
300
200
100
0
*
Sham
BDL
WT
*Ogt*-KO
F
Liver Necrosis Score
5
4
3
2
1
0
Con-sham
KO-sham
Con-BDL
KO-BDL
Liver Inflammation Score
4
3
2
1
0
Liver Bile duct proliferation Score
4
3
2
1
0
p=0.058
Liver Fibrosis Score
4
3
2
1
0
*
G
Sham
BDL-7 days
WT
*Ogt*-KO
WT
*Ogt*-KO
H&E
Sirius Red
CK19
Area % (SR)
2.5
2.0
1.5
1.0
0.5
0.0
*
*
WT
*Ogt*-KO
WT
*Ogt*-KO
Sham
BDL
Area % (CK19)
4
3
2
1
0
*
*
WT
*Ogt*-KO
WT
*Ogt*-KO
Sham
BDL

### Figure S2

(A) Schematic illustration of the Rosa26-OGT × CK19-Cre system used to achieve cholangiocyte-specific overexpression of OGT.

(B) Immunohistochemical staining images of Ogt in the livers. Scale bars, 100 μm.

(C) Immunohistochemical staining images of Ogt in the livers. Scale bars, 100 μm.

(D) Serum levels of AST and ALP in the indicated groups of mice. n = 5 mice per group.

(E) Relative mRNA levels of fibrosis-related genes in the livers of indicated groups of mice. n = 5 mice per group.

(F) Histology assessment (scores) of liver necrosis, inflammation, bile duct proliferation and fibrosis. n = 5-6 mice per group.

(G) Sirius red staining and immunohistochemical staining images of CK19 in liver sections of indicated groups of mice (left panel). Scale bars, 100 μm. Representative quantification of the relative positive area of Sirius Red staining and CK19 immunohistochemical staining in liver tissues (right panel). n = 5 mice per group.

(H) Biochemical analysis of liver hydroxyproline content. n = 5 mice per group.

### Fig S3

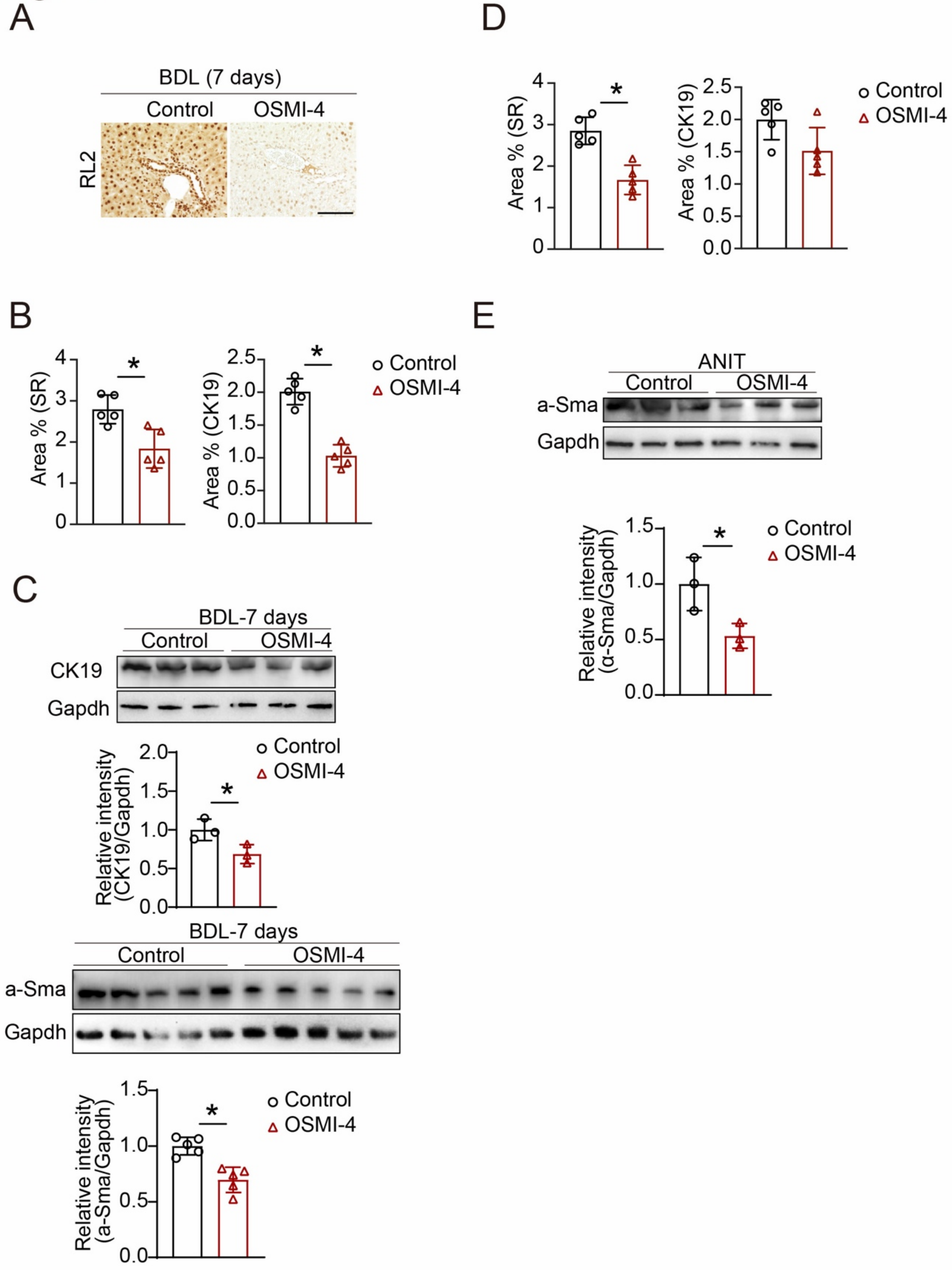


A
BDL (7 days)
Control
OSMI-4
RL2
B
Area % (SR)
4
3
2
1
0
*
Area % (CK19)
2.5
2.0
1.5
1.0
0.5
0.0
*
Control
OSMI-4
C
BDL-7 days
Control
OSMI-4
CK19
Gapdh
Relative intensity (CK19/Gapdh)
2.0
1.5
1.0
0.5
0.0
*
Control
OSMI-4
BDL-7 days
Control
OSMI-4
a-Sma
Gapdh
Relative intensity (a-Sma/Gapdh)
1.5
1.0
0.5
0.0
*
Control
OSMI-4
D
Area % (SR)
4
3
2
1
0
*
Area % (CK19)
2.5
2.0
1.5
1.0
0.5
0.0
Control
OSMI-4
E
ANIT
Control
OSMI-4
a-Sma
Gapdh
Relative intensity (α-Sma/Gapdh)
1.5
1.0
0.5
0.0
*
Control
OSMI-4

**Figure S3**

(A) Immunohistochemical staining images of RL2 in the livers. Scale bars, 100 □m.

(B) Representative quantification of the relative positive area of Sirius Red staining and CK19 immunohistochemical staining in liver tissues (lower panel). n = 5 mice per group.

(C) Representative western blots of a-Sma and CK19 protein levels in the livers. Gapdh served as the loading control.

(D) Representative quantification of the relative positive area of Sirius Red staining and CK19 immunohistochemical staining in liver tissues (lower panel). n = 5 mice per group.

(E) Representative western blots of a-Sma protein levels in the livers. Gapdh served as the loading control.

Fig S4

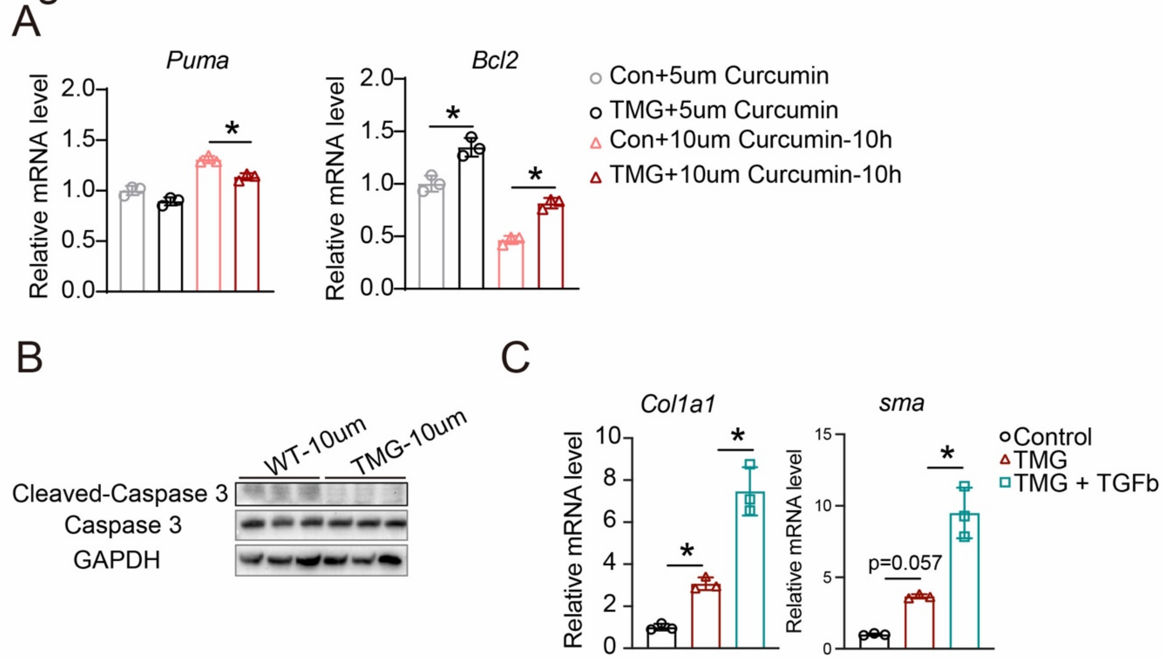


**Figure S4**

(A) Relative mRNA levels of cell apoptosis-related genes in the portal fibroblasts.

(B) Representative western blots of Caspase-3 protein levels in the portal fibroblasts. Gapdh served as the loading control.

(C) Relative mRNA levels of fibrosis-related genes in the portal fibroblasts of indicated groups.

### Fig S5

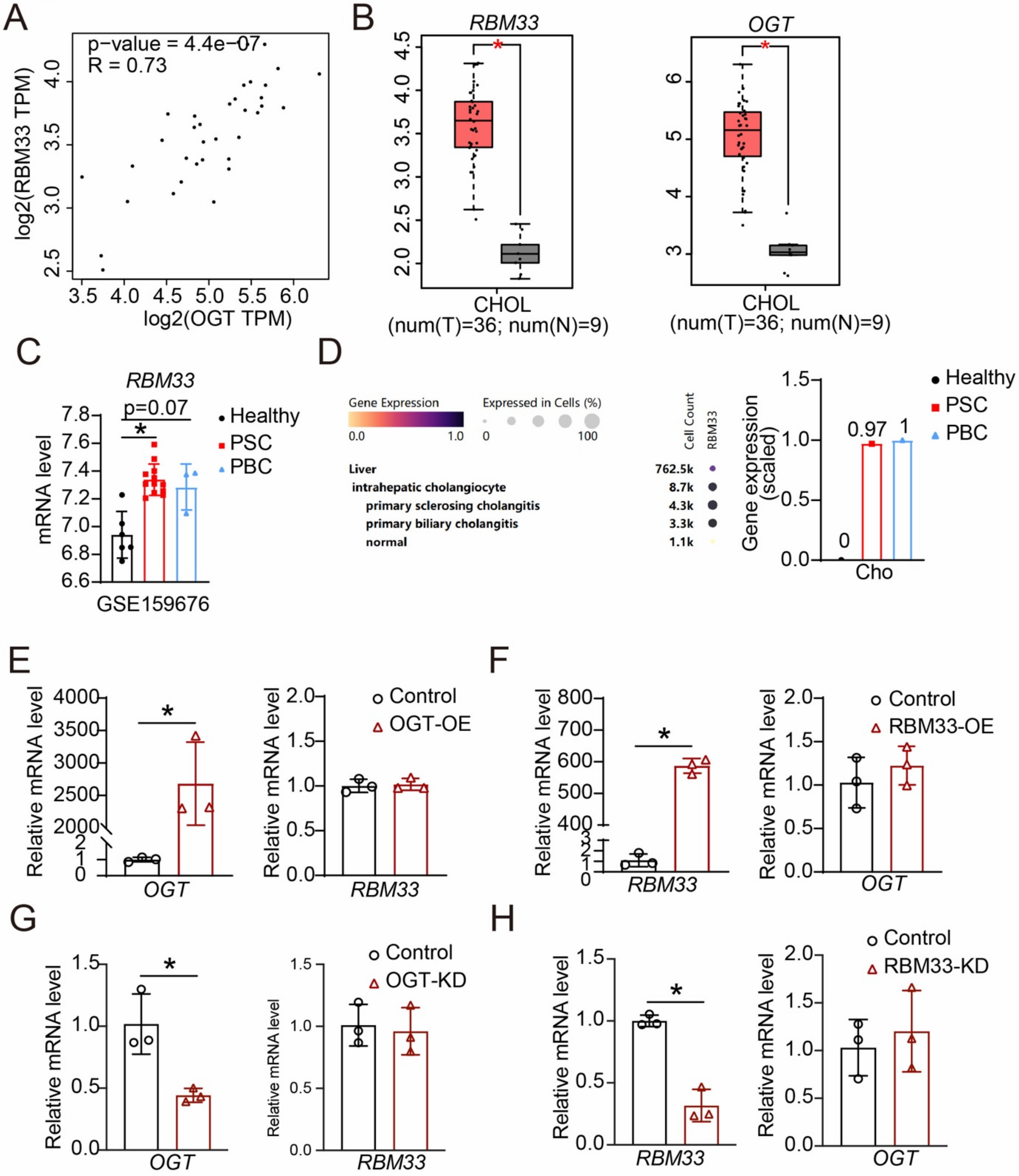

A
p−value = 4.4e−07
R = 0.73
log2(RBM33 TPM)
2.5 3.0 3.5 4.0
3.5 4.0 4.5 5.0 5.5 6.0
log2(OGT TPM)
B
RBM33
*
2.0 2.5 3.0 3.5 4.0 4.5
CHOL
(num(T)=36; num(N)=9)
OGT
*
3 4 5 6
CHOL
(num(T)=36; num(N)=9)
C
RBM33
p=0.07
*
mRNA level
7.8
7.6
7.4
7.2
7.0
6.8
6.6
GSE159676
Healthy
PSC
PBC
D
Gene Expression
0.0 1.0
Expressed in Cells (%)
0 100
Cell Count
RBM33
Liver 762.5k
intrahepatic cholangiocyte 8.7k
primary sclerosing cholangitis 4.3k
primary biliary cholangitis 3.3k
normal 1.1k
Gene expression (scaled)
1.5
1.0
0.5
0.0
0
0.97
1
Cho
Healthy
PSC
PBC
E
Relative mRNA level
4000
3500
3000
2500
2000
2
1
0
*
OGT
Relative mRNA level
2.0
1.5
1.0
0.5
0.0
RBM33
Control
OGT-OE
F
Relative mRNA level
800
700
600
500
400
3
2
1
0
*
RBM33
Relative mRNA level
2.0
1.5
1.0
0.5
0.0
OGT
Control
RBM33-OE
G
Relative mRNA level
1.5
1.0
0.5
0.0
*
OGT
Relative mRNA level
1.5
1.0
0.5
0.0
RBM33
Control
OGT-KD
H
Relative mRNA level
1.5
1.0
0.5
0.0
*
RBM33
Relative mRNA level
2.0
1.5
1.0
0.5
0.0
OGT
Control
RBM33-KD

**Figure S5**

(A) Pearson correlation analyses of the correlation between human OGT mRNA level and the RBM33 mRNA via GEPIA.

(B) Relative mRNA level of RBM33 and OGT in cholangiocarcinoma.

(C) Relative RBM33 mRNA levels in the livers of indicated groups from GSE159676.

(D) Human liver single cell analysis for RBM33 from cellxgene.

(E and F) Real-time PCR analysis of RBM33 and OGT levels in the 293T cells from the indicated groups.

(G and H) Real-time PCR analysis of RBM33 and OGT levels in the 293T cells from the indicated groups.

### Fig S6

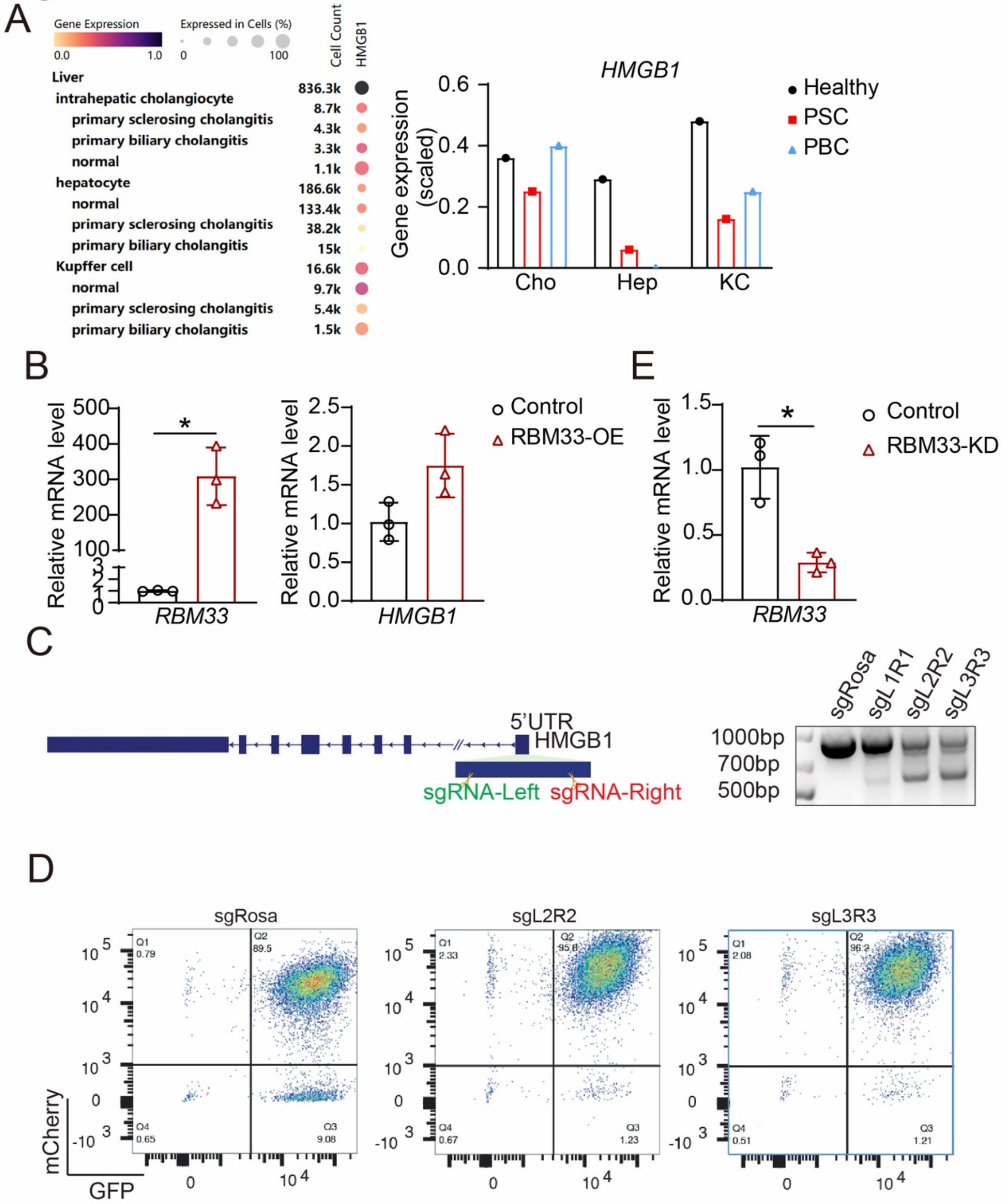


A
Gene Expression
0.0 1.0
Expressed in Cells (%)
0 100
Cell Count
HMGB1
Liver 836.3k
intrahepatic cholangiocyte 8.7k
primary sclerosing cholangitis 4.3k
primary biliary cholangitis 3.3k
normal 1.1k
hepatocyte 186.6k
normal 133.4k
primary sclerosing cholangitis 38.2k
primary biliary cholangitis 15k
Kupffer cell 16.6k
normal 9.7k
primary sclerosing cholangitis 5.4k
primary biliary cholangitis 1.5k
HMGB1
Gene expression (scaled)
0.6
0.4
0.2
0.0
Cho
Hep
KC
Healthy
PSC
PBC
B
Relative mRNA level
500
400
300
200
100
3
2
1
0
*
RBM33
Relative mRNA level
2.5
2.0
1.5
1.0
0.5
0.0
HMGB1
Control
RBM33-OE
E
Relative mRNA level
1.5
1.0
0.5
0.0
*
RBM33
Control
RBM33-KD
C
5'UTR
HMGB1
sgRNA-Left
sgRNA-Right
sgRosa
sgL1R1
sgL2R2
sgL3R3
1000bp
700bp
500bp
D
mCherry
GFP
sgRosa
$10^5$
$10^4$
$10^3$
0
$-10^3$
Q1 0.79
Q2 89.5
Q3 9.08
Q4 0.65
0
$10^4$
sgL2R2
$10^5$
$10^4$
$10^3$
0
$-10^3$
Q1 2.33
Q2 95.8
Q3 1.23
Q4 0.67
0
$10^4$
sgL3R3
$10^5$
$10^4$
$10^3$
0
$-10^3$
Q1 2.08
Q2 96.2
Q3 1.21
Q4 0.51
0
$10^4$

### Figure S6

(A) Human liver single cell analysis for HMGB1 from cellxgene.

(B) Real-time PCR analysis of RBM33 and HMGB1 levels in the 293T cells from the indicated groups.

(C) Schematic illustration and genomic PCR validation of CRISPR/Cas9-mediated deletion of the RBM33-binding region within the HMGB1 5′ untranslated region (5′UTR). Two flanking sgRNAs, linked to GFP and mCherry reporters, respectively, were used to excise the targeted region. $GFP^{+}/mCherry^{+}$ double-positive cells were isolated by FACS, and genomic PCR products were analyzed by agarose gel electrophoresis to assess deletion efficiency with different sgRNA pairs.

(D) Representative flow cytometry plots showing GFP and mCherry expression in cells transduced with control sgRNAs (sgRosa) or HMGB1 5′UTR-targeting sgRNA pairs (sgL2R2 and sgL3R3). $GFP^{+}/mCherry^{+}$ double-positive cells were isolated by fluorescence-activated cell sorting (FACS) for subsequent analyses.

(E) Real-time PCR analysis of RBM33 in the 293T cells from the indicated groups.

Fig S7

A

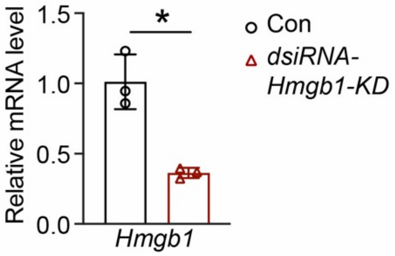



**Fig.S7.**

(A) Relative Hmgb1 mRNA levels in control and Hmgb1-knockdown cholangiocytes.

**Supplementary Table 1. Demographic and clinical characteristics of patients with PSC and PBC**

| Patient ID | Disease | Sex | Age (years) | Clinical/Histopathological Characteristics | Total bilirubin (mg/dL) | Creatinine (mg/dL) | AST (U/L) | ALP (U/L) | Albumin (g/dL) |
| --- | --- | --- | --- | --- | --- | --- | --- | --- | --- |
| UMN-555 | PBC | M | 60 | Cirrhosis, primary biliary | 12.7 | 1.2 | 195 | 350 | — |
| UMN-894 | PBC | F | 50 | Cirrhosis, primary biliary | — | — | — | — | — |
| UMN-871 | PBC | M | 67 | Cirrhosis, primary biliary | 15 | 3.2 | — | — | — |
| UMN-911 | PBC | M | 59 | Cirrhosis; grade 0, stage 4; ESLD | 1.3 | 0.9 | 45 | 250 | 2.3 |
| UMN-1378 | PBC | M | 35 | Cirrhosis with extensive cholestasis secondary to PBC; ESLD | 30 | 3.8 | 54 | 356 | 2.8 |
| UMN-1757 | PBC | F | 66 | Cirrhosis, primary biliary | — | — | — | — | — |
| UMN-925 | PBC | F | 36 | End-stage cirrhosis with no activity; pruritus, jaundice, coagulopathy, and esophageal bleeding; Stage 4 | 5.7 | 0.7 | 125 | 599 | 3 |
| UMN-764 | PSC | M | 40 | Primary sclerosing cholangitis; jaundice | 2 | 1 | 157 | 404 | — |
| UMN-1055 | PSC | M | 68 | End-stage liver cirrhotic disease due to PSC; End-stage cirrhosis | 1.9 | 1.9 | 40 | 163 | 2.7 |
| UMN-1087 | PSC | M | 62 | End-stage liver failure secondary to PSC; cirrhosis | 19.1 | 1.81 | 91 | 303 | 2.5 |
| UMN-1128 | PSC | M | 41 | Cirrhosis; no evidence of malignancy | — | 0.64 | — | — | 2.9 |
| UMN-1139 | PSC | M | 30 | PSC for 5 years; cirrhosis secondary to PSC | 14.3 | 0.8 | 350 | 236 | 2.3 |
| UMN-1182 | PSC | M | 55 | Recurrent PSC after liver transplantation; acute and chronic rejection | 26.8 | 2.4 | 56 | 116 | 2.3 |
| UMN-1148 | PSC | M | 43 | PSC with established cirrhosis; Stage 4 | 9.3 | 0.8 | 195 | 297 | 2.7 |
| UMN-1383 | PSC | M | 48 | ESLD secondary to PSC; established cirrhosis | 8.5 | 1 | 124 | 440 | 3.2 |
| UMN-1104 | PSC | M | 50 | PSC; post-liver transplantation | 33.2 | 0.89 | 72 | 217 | 2.7 |

**Abbreviations:** PSC, primary sclerosing cholangitis; PBC, primary biliary cholangitis; ESLD, end-stage liver disease; AST, aspartate aminotransferase; ALP, alkaline phosphatase.

**Note:** Missing clinical information is indicated by “—”.
